# Mutant Calreticulin reshapes the MHC-I immunopeptidome in myeloproliferative neoplasms and generates immunogenic tumor antigens

**DOI:** 10.64898/2026.12.11.772630

**Authors:** Najla Arshad, Nathalie Vigneron, Cansu Cimen Bozkus, Arman Bashirova, Leandra Velasquez, Vincent Stroobant, Stefan Naulaerts, Manon Martin, Mary Carrington, Nina Bhardwaj, Benoît Van den Eynde, Peter Cresswell

## Abstract

Calreticulin (CALR) is an endoplasmic reticulum (ER) chaperone facilitating glycoprotein folding and immune regulation. CALR mutants that have altered chaperone function drive approximately 30% of myeloproliferative neoplasms (MPNs), which are chronic, incurable blood cancers. Although CALR mutations have been shown to impair antigen presentation by major histocompatibility complex-I (MHC-I), their impact on the MHC-I immunopeptidome in MPN remains unknown. Here, we characterized the MHC-I immunopeptidome of Marimo cells, a human MPN-derived myeloid cell line carrying CALR mutations, using mass spectrometry. Although CALR ablation or mutation downregulated surface MHC-I, the different allotypes exhibited varied reliance on CALR for expression and peptide presentation. Paradoxically, glycoprotein-derived peptide presentation increased. Our findings suggest this altered repertoire stems from lost CALR chaperone function combined with defective peptide loading. Crucially, we identified tumor-associated antigens from myeloid-specific glycoproteins, myeloperoxidase and proteinase3 in cells expressing mutant CALR. A subset of these antigens elicited CD8+ T cell responses in immunogenicity assays using ex vivo primed human peripheral blood T cells, highlighting their potential as therapeutic targets for mutant CALR-driven MPNs.

**Graphical abstract:** 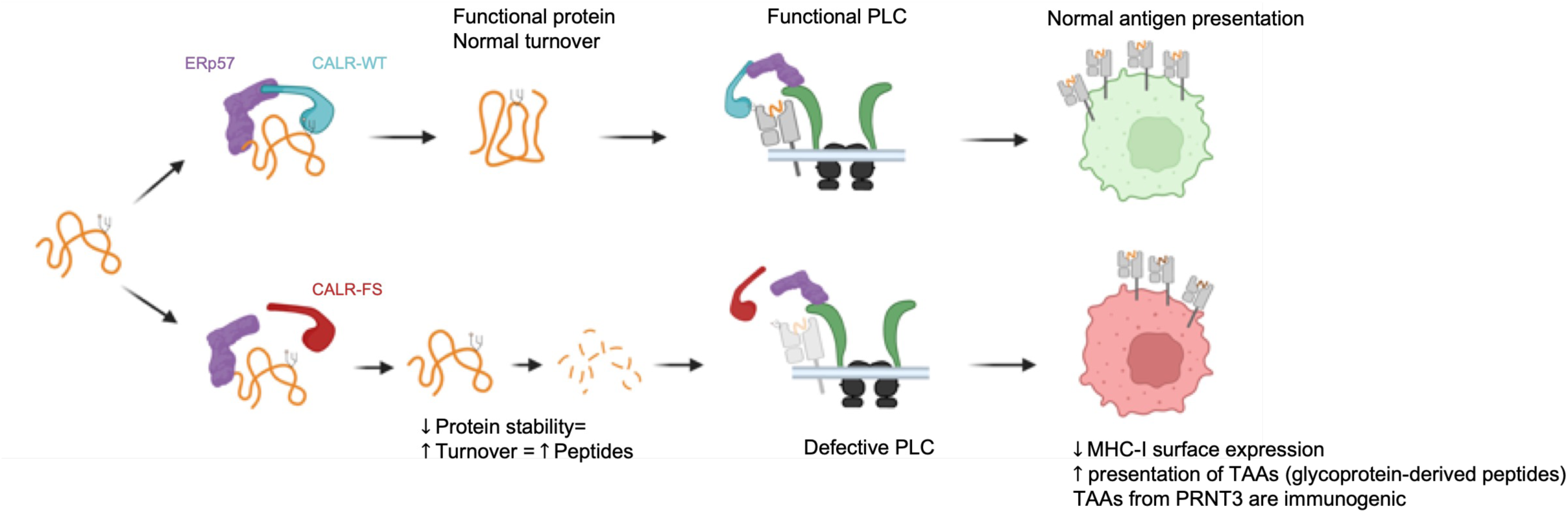

## Introduction

Antigenic tumor-derived peptide recognition by primed CD8+ T cells allows discrimination of cancer cells from healthy cells and their elimination. However, cancer cells employ various strategies to avoid detection and elimination by the immune system, one of which is the downregulation of Major Histocompatibility Complex class I (MHC-I) molecules^1^. MHC-I is a heterodimer of a highly polymorphic glycosylated heavy chain and beta2-microglobulin (β_2_m) that binds to peptides derived from the turnover of intracellular proteins. Antigen presentation by MHC-I is facilitated by the concerted action of a set of proteins that constitute the peptide loading complex (PLC), which regulates peptide binding in the endoplasmic reticulum (ER) ^2, 3, 4^. Calreticulin (CALR), an ER lectin chaperone, interacts with newly formed MHC-I heterodimers and recruits them to the PLC via its interaction with ERp57, a thiol oxidoreductase linked by a disulfide bond to the PLC component tapasin. Tapasin is a peptide editor that facilitates loading of peptides onto MHC-I. It associates with the heterodimeric Transporter associated with Antigen Presentation (TAP), which imports peptides into the ER from the cytosol. Unlike TAP or tapasin^5, 6^, the impact of the absence of CALR on antigen presentation is only now emerging^7, 8^.

In 2013, dominant somatic mutations in CALR that drive a subset of myeloproliferative neoplasms (MPNs)^9, 10^ were discovered. MPNs are rare, chronic blood cancers that can only be cured by a bone marrow transplant. They can progress to secondary acute myeloid leukemia, which has a poor outcome (<6-month survival)^11^. CALR mutations in MPN are insertions or deletions in exon 9, which encodes the C-terminal domain of CALR, that lead to a +1 bp frameshift, resulting in a novel C terminus shared across patients. We have previously shown that while frameshift mutant CALR (CALR-FS) can interact with MHC-I, it does not efficiently recruit MHC-I to the PLC: it does not interact with ERp57 and tapasin and is instead secreted from the cells^12^. Expression of CALR-FS alters MHC-I stability, implying an altered peptide repertoire^12^. Further, the mutation impacts the chaperone function of CALR, leading to the increased instability and turnover of client proteins, including the myeloid-specific glycoproteins myeloperoxidase (MPO) and proteinase 3 (PRTN3)^13, 14^. Enhanced turnover of these proteins has been observed both in cell lines and patients harboring homozygous CALR mutations^14^, potentially impacting peptide presentation and additionally facilitating the development of novel MPN-targeted therapies.

To understand how the fundamental process of antigen presentation is regulated by CALR in health and disease, and to identify potential tumor-associated antigens in mutant CALR-driven MPNs, we employed mass spectrometry (MS)-based analysis to characterize the peptide repertoire (immunopeptidome) of an MPN patient-derived, neutrophil-like, myeloid cell line, Marimo cells engineered to express either no CALR, CALR-WT (wild type) or CALR-FS, and biochemically delineated the mechanisms underlying the altered antigen presentation. We find that the expression of CALR-FS largely phenocopies the deletion of CALR such that the antigen loading machinery is functionally compromised. We see a differential reliance on CALR by different human leukocyte antigen (HLA) class I allotypes for surface expression and peptide presentation, and we find an enrichment in the presentation of peptides from glycoproteins, in particular MPO and PRTN3, a subset of which are immunogenic. Thus, we establish the role of CALR in determining the immunopeptidome and a role for CALR-FS in generating tumor-associated antigens that may have therapeutic potential.

## Results

### Cells lacking CALR or expressing CALR-FS have lower surface MHC-I due to impaired peptide loading

We ablated endogenous CALR expression and generated derivatives of the Marimo cell line, originally established from a patient with MPN who developed secondary acute myeloid leukemia (AML) during treatment^15^, that either expressed no CALR (CALR-null), wildtype CALR (CALR-WT), the most commonly occurring Type 1 mutation, a deletion of 52 bases (CALR -FS^DEL^), or the most commonly occurring Type 2 mutation, an insertion of 5 bp (CALR-FS^INS^)^12^ (Fig. 1A, B). The CALR-null cells and cells expressing CALR-FS showed reduced expression of surface MHC-I compared to CALR-WT-expressing cells (Fig. 1C).

**Figure 1.**
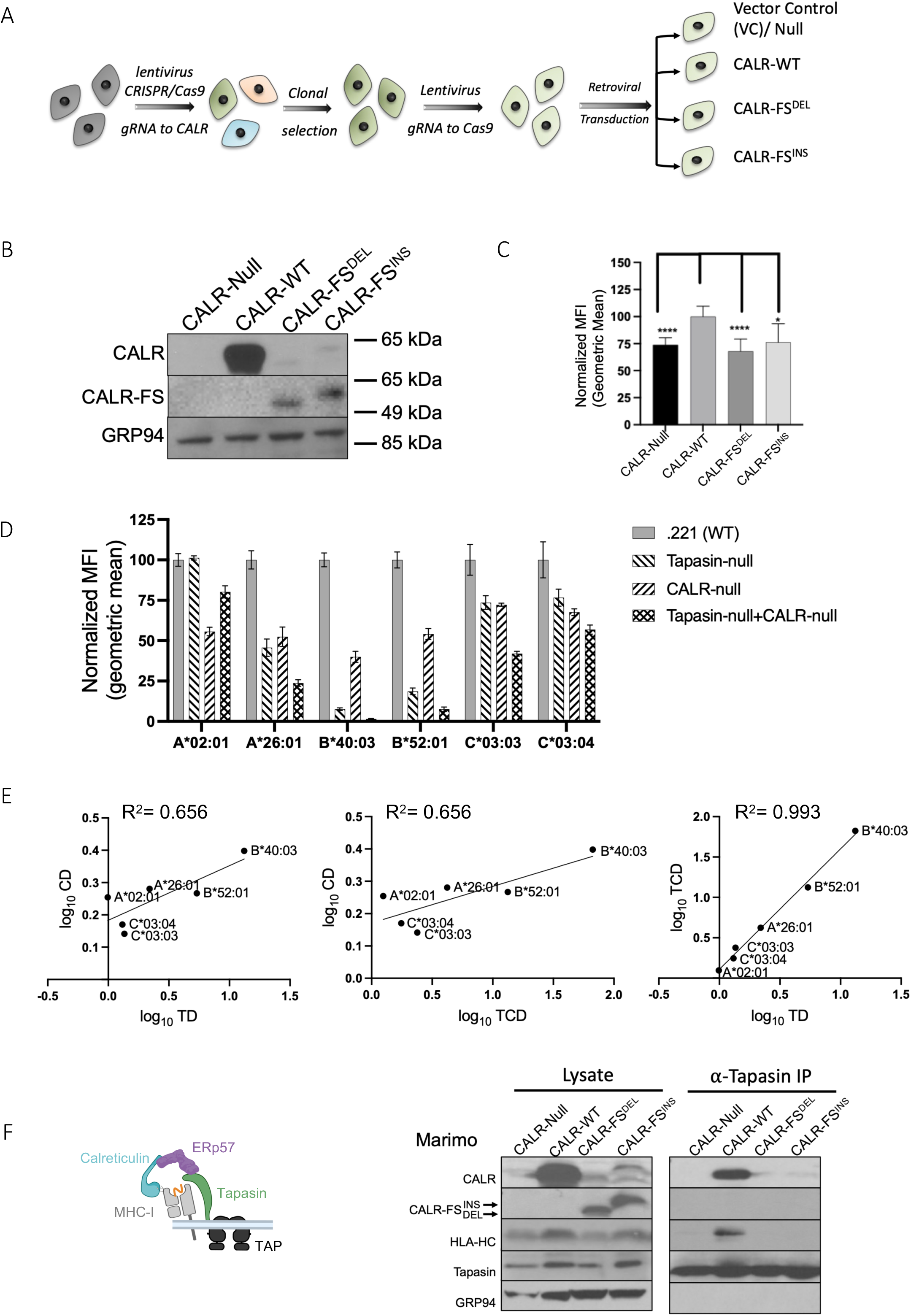
Generation and characterization of the Marimo cell variants. *A*, Endogenous calreticulin (CALR) was knocked out by CRISPR/Cas9 using a lentiviral approach. The CRISPR/Cas9 approach was further used to remove the originally transfected Cas9. CALR- and Cas9-null cells were cloned and then back transfected with an empty vector control (Null), CALR-WT, CALR-FS^DEL^ or CALR-FS^INS^. *B*, Western blot showing the expression of all forms of calreticulin (CALR) and mutant calreticulin (CALR-FS) in the four cell lines. GRP94 was used as loading control. *C*, MHC class I surface expression in the four Marimo cell variants analyzed by flow cytometry, normalized to WT cells (100%). *D*, Flow cytometric analysis of surface expression of Marimo HLA-I allotypes expressed individually in wildtype .221 cells (WT) or in cells lacking tapasin (Tapasin-null) or CALR (CALR-null) or both (Tapasin-null+CALR-null). *E,* Correlation analysis of tapasin dependence (TD) with CALR dependence (CD) (left), tapasin+CALR dependence (TCD) with CALR dependence (CD) (middle), and tapasin+CALR dependence (TCD) with tapasin dependence (TD) (right). *F,* Analysis of PLC composition (left) by Western blot of the cell lysates and co-immunoprecipitated proteins after immunoprecipitation of the PLC by tapasin (right). GRP94 was used as loading control. Qualitative data shown are a representation of at least three independent experiments. Quantitative data shown are mean ± S.D. (error bars) of three experiments. Statistical significance was evaluated using the unpaired Student’s t test; *p < 0.05; **p < 0.01; ***p < 0.001; ns, not significant.

Tapasin deletion is known to impact the surface expression of HLA-I allotypes^16^, albeit to different extents^5, 17^. We asked whether a similar allotype-specific dependence was seen for CALR and compared it to their tapasin dependence. We analyzed the surface expression of the Marimo HLA-I allotypes individually (HLA-A*02:01, HLA-A*26:01, HLA-B*40:03, HLA-B*52:01 and HLAC*03:03/04) following transduction of the human B cell line 721.221, which lacks functional HLA class I genes^18^, and in its derivatives that lack expression of CALR, tapasin or both (Fig. S1A). We found a ∼40% decrease in surface expression of HLA-A and -B allotypes in CALR-null cells (Fig. 1D), while the HLA-C allotypes showed only a ∼25% decrease, indicating a lower reliance on CALR. HLA-C expression was similarly affected in the tapasin-null cells while the HLA-B allotypes showed a ∼80% reduction in surface expression, indicating their higher dependence on tapasin than CALR. HLA-A*26:01 expression was reduced by ∼40% in both the CALR-null and tapasin-null cells, while HLA-A*02:01 expression was unaffected in the tapasin-null cells. In the double knockout, the decrease in surface expression appeared to be an additive effect of CALR and tapasin deletion for all allotypes except HLA-A*02:01, which showed only a 25% downregulation. Although tapasin-dependence (TD) and tapasin+CALR-dependence (TCD) correlated positively with CALR-dependence (Fig. 1E, left and middle), the correlation between TCD and TD was much stronger. (Fig. 1E, right), suggesting a dominant effect of TD over CD in the double knock-outs. In accordance with the downregulation seen in CALR-null 221 cells, the surface expression levels of HLA-A and HLA-B allotypes in Marimo cells were also decreased by 30-40% in CALR-FS cells when compared to CALR-WT cells (Fig. S1B). To determine if this downregulation was due to an impairment of the PLC assembly (Fig. 1F, left), we immunoprecipitated tapasin and analyzed the co-immunoprecipitating proteins. Neither CALR-FS^DEL^ or CALR-FS^INS^ was incorporated into the PLC and there was no detectable interaction of MHC-I with the PLC in the absence of CALR or the presence of the CALR-FS variants (Fig. 1F, right). Given the impairment of PLC function and downregulation of MHC-I expression, we hypothesized that the MHC-I immunopeptidome would be altered in Marimo cells deficient in CALR or expressing CALR-FS.

### Alterations in CALR mediate quantitative changes in the immunopeptidome

We analyzed the immunopeptidome of the four Marimo derivatives using a high-throughput approach^19^ wherein we immunoprecipitated the MHC-I molecules from cell lysates, acid-eluted bound peptides and analyzed them by LC-MS/MS (Fig. 2A, Figure S2). Peptides with unique sequences were identified through spectral search with the SearchGui (12807) and Maxquant (6289) frameworks^20, 21^(Fig. 2B). The 5969 peptides identified in both were considered for further analysis and had the expected length distribution, predominantly comprising 9- or 10-amino acid peptides (Fig. 2C). As expected, most were derived from proteins in UniProt annotated as nuclear and cytosolic (Fig. 2D)^22^. Corroborating the MS data, 95.8% of the identified peptides were predicted by NetMHCpan4.1 to bind (rank <2) to at least one of the HLA allotypes expressed by the Marimo cells and 84.9% were predicted to be strong binders (rank <0.5) (Fig 2E).

**Figure 2.**
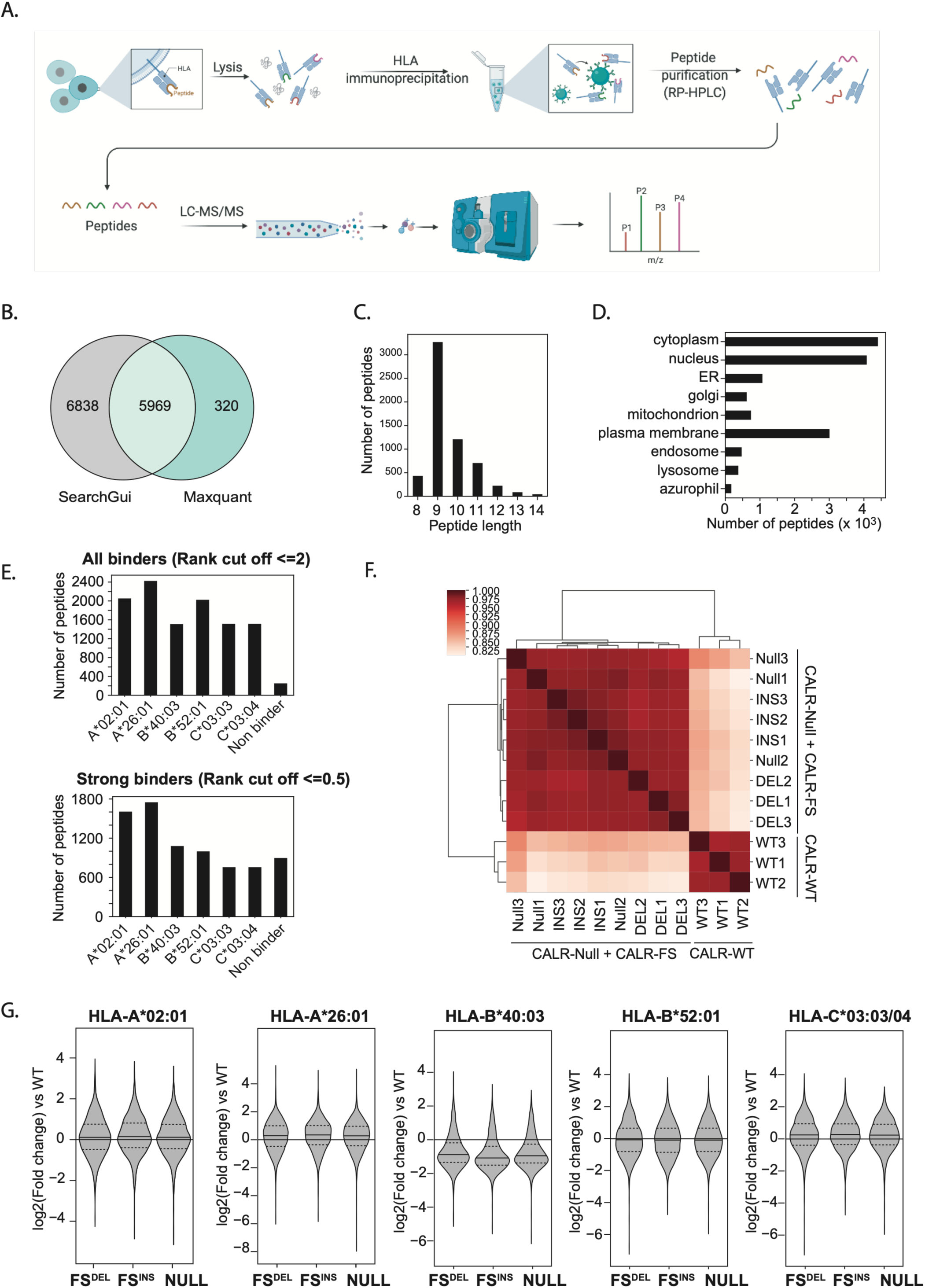
Comparison of the peptidome of cells expressing WT calreticulin, no calreticulin or frameshifted calreticulin. *A*, Workflow of peptide elution and analysis (3 biological replicates with 2 technical replicates each). Following lysis of the cell pellets, MHC class I/peptide complexes were isolated by immunoaffinity purification with a pan-MHC class I antibody (W6/32). Acid-eluted peptides were then purified through reverse phase C18 extraction and injected on the LC-MS/MS analyzer to obtain MS/MS spectra. MS database searches were performed using SearchGui and Maxquant. *B*, Venn diagram representing the number of unique peptides identified using the SearchGui and Maxquant analysis. *C*, Length distribution and *D*, cellular origin of the peptides retained for the analysis. *E*, Number of peptides with unique sequences predicted to bind to the MHC-I molecules expressed on the Marimo cell lines combined with a predicted rank ≤ 2, representing all binders (top) or ≤ 0.5, representing strong binders (bottom). Non-binders are peptides that could not be assigned to any allotype by NetMHCpan4.1. *F*, Spearman correlation analysis of the peptidome of cells expressing wildtype calreticulin (CALR-WT), no calreticulin (CALR-Null) and frameshifted mutant calreticulin (CALR-FS^DEL^ and CALR-FS^INS^). Heat map visualization shows Spearman correlation coefficients. Each biological replicate is indicated by the number following the name of the sample (Null, WT, DEL and INS). *G*, Impact of CALR mutation or deficiency on the frequency of peptides presented by the indicated HLA class I molecule. Log2 fold changes (Log2FC) in HLA class I–restricted peptide abundance was calculated by comparing the CALR-Null, CALR-FS^DEL^ and CALR-FS^INS^ cells to WT cells. The line at 0 indicates reference to WT (no change). Distributions are shown as violin plots, with the median indicated by a solid black line and the 25th and 75th percentiles by dotted lines. Statistical analysis was performed using one-sample Wilcoxon signed-rank test (****, p<0.0001).

We then asked whether CALR-FS or CALR-null cells presented distinct peptide repertoires compared to CALR-WT expressing cells and found only a small number of the almost 6000 peptides identified were uniquely presented in the CALR-FS (13 peptides) or CALR-null cells (14 peptides), of which 13 peptides were shared. While the same peptides were largely presented across the 4 Marimo cell line variants, the relative abundance of peptides as measured by their signal intensity was dramatically different between the CALR-WT-expressing cells and the CALR-null or CALR-FS cells (Fig. 2F).

To determine whether these changes were associated with differences in peptide abundance across HLA class I allotypes, we measured the median log₂ fold change (FC) in abundance of peptides predicted to bind each MARIMO class-I allotype (Fig. 2G). Approximately 50% of HLA-B*40:03-binding peptides in cells expressing CALR-null or CALR-FS mutants exhibited a *more than* 2-fold decrease in abundance compared to WT cells, indicating fewer peptides were presented. This aligns with the dependence of this allotype on CALR for its surface expression (Fig. 1D). Conversely, other HLA allotypes showed only minor changes in median log_2_FC, with HLA-A26:01 and HLA-C*03:03/04 exhibiting a limited increase of 20% in median log₂ fold change.

To further evaluate how CALR shapes the immunopeptidome, we first compared the HLA-peptide repertoire of CALR-WT and CALR-null cells. While the downregulation of peptides presented on the surface CALR-null cells was expected (Fig. 3A, blue dots indicating at least a 2-fold downregulation), 1057 peptides were significantly more abundant on the CALR-null cells compared to the peptidome of CALR-WT (Fig. 3A, yellow dots indicating at least a 2-fold enrichment). Accordingly,1103 and 1295 peptides were at least two-fold more abundant in cells expressing CALR-FS^INS^ and CALR-FS^DEL^, respectively, when compared to CALR-WT cells (Fig. S3A, S3B, yellow dots). The immunopeptidomes of CALR-FS^INS^ and CALR-FS^DEL^ mutants closely phenocopied that of CALR-null cells (Fig. S3C, S3D).

**Figure 3.**
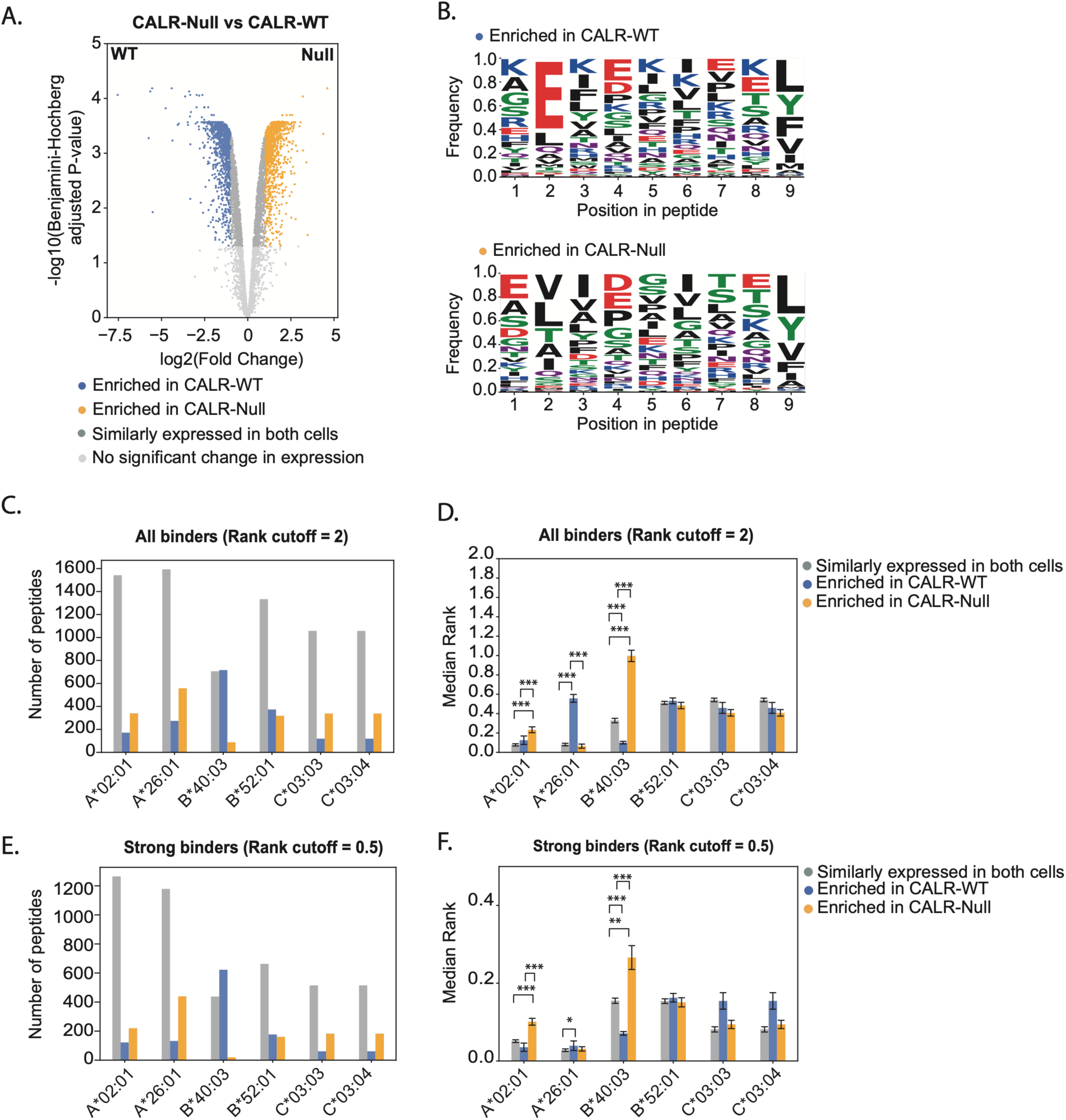
Comparison of the abundance of peptides presented on cells expressing WT Calreticulin or no calreticulin (CALR-Null). *A,* Volcano plot illustrating the differential expression analysis comparing the peptidome of CALR-Null cells *versus* CALR-WT cells. Light Gray dots are peptides whose expression is not significantly affected by the presence or absence of calreticulin. Dark gray peptides have fold change (FC) expression between 0.5 and 2, which is significant but considered as unaffected by the absence of CALR. Blue dots are peptides whose expression is at least 2-fold lower on CALR-Null cells when compared to the CALR-WT. Yellow dots represent peptides whose expression is at 2-fold higher on CALR-Null cells when compared to the CALR-WT cells. *B*, Amino acid frequency at the positions P1 through P9 of the 9-mer peptides, which are enriched in WT (FC >2) vs those that are enriched in the CALR-Null cells (FC >2). *C-F*, Number and median rank of peptides predicted to bind the indicated HLA-I molecules. Binding strength was defined using the NetMHCpan4.1. Peptide Rank: binders exhibit a threshold rank ≤ 2 (*C, D*) and strong binders exhibit a threshold rank ≤ 0.5 (*E, F*). Statistical analysis was performed using one-sample Wilcoxon signed-rank test (****, p<0.0001)

### HLA class I allotypes exhibit different CALR dependencies for peptide presentation

We next evaluated the nature of the enriched peptides presented by the various allotypes in the Marimo derivatives. We first examined the sequence signatures of the peptides whose expression was diminished in the CALR-null cells (Fig. 3B, top). Peptides bearing an E (glutamate) residue in position 2, which is characteristic of peptides presented by HLA-B*40:03^21^, were less abundant in the peptides extracted from the CALR-null cells (Fig. 3B, top). However, peptides that bore T (threonine), A (alanine) or hydrophobic residues such as V (valine), L (leucine) or I (isoleucine) at position 2 were enriched in CALR-null cells (Fig. 3B, bottom), which are characteristic of peptides likely to bind the Marimo allotypes HLA-A*26:01, HLA-A*02:01 or HLA-C*03:03/04^23^. Similar results were obtained comparing the peptides profiles of CALR-FS cells with CALR-WT cells (Fig. S4A,B), further demonstrating that the immunopeptidomes of CALR-null and CALR-FS cells phenocopy each other, and that the peptides enriched in these cells have a unique signature compared to those enriched in CALR-WT expressing cells.

To further assess whether CALR reshapes the peptide repertoire in an allotype-specific manner, we evaluated the rank and number of individual peptides predicted to bind each allotype in the Marimo derivatives using the NetMHCpan4.1. Prediction analyses included both weak and strong binders (rank ≤2, Figure 3C,D and S4C,E) and strong binders only (rank ≤0.5 Fig 3E,F and S4D,F). In the case of HLA-B*40:03, the number of peptides enriched in the CALR-null or CALR-FS cells was low, and their median binding rank was ∼1, indicating weak binding. However, the rank of peptides more abundant in the CALR-WT had a median rank of ∼0.08, indicating very strong binding (Fig. 3C,D, Fig. S4C,E). This trend continued even in stringent conditions, when peptides with a NetMHC rank **≤**0.5 were considered (Fig. 3E,F, Fig. S4D,F), in keeping with the dependence of HLA-B*40:03 on CALR for surface expression (Fig. 1D) and peptide presentation (Fig. 2F, 3B). In contrast, we found an enrichment of the number of HLA-A*26:01- and HLA-A*02:01 binders in the CALR-null and CALR-FS cells (Fig. 3C,E, Fig. S3C-F left), accompanied by an increased affinity of the enriched peptides (rank **≤**2) for the HLA-A*26:01 molecule (Fig. 3D, Fig. S4C,E right). However, this trend diminished when the stringency was increased to consider only strong binders (rank **≤** 0.5) (Fig. 3F, Fig. S4D,F right), while no such change in affinity for HLA-A*02:01 was observed in either condition. Finally, minimal to no change in peptide number (Fig. 3D,F, Fig. S4C) or affinity (Fig. 3C,E Fig. S4D-G) was observed for HLA-B*52:01, and HLA-C*03:03/04. Thus, we see a variable dependence on CALR for antigen presentation that is allotype specific. Next, we investigated the proteins from which these enriched peptides were derived.

### Peptides derived from glycoproteins are enriched in the immunopeptidome of CALR-null and CALR-FS

### expressing cells

The altered chaperone function of CALR-FS causes an increased turnover of its client glycoproteins^13, 14^, which could potentially impact peptide repertoire^24^. Indeed, when we compared the immunopeptidomes of CALR-WT cells, and CALR-FS cells we found the latter were enriched in the frequency of peptides derived from glycoproteins (Fig. 4A-C). A UniProt database^25^ search indicated that these glycoproteins are primarily localized to the azurophil, a specialized lysosomal compartment found in neutrophils (Fig. 4B,C). The proteins that yielded the most peptides presented by CALR-FS-expressing cells were from the myeloid azurophil glycoproteins myeloperoxidase (MPO) and proteinase 3 (PRTN3) (Fig. 4D,E, F). Strikingly, proper folding of MPO and PRTN3 require CALR: increased turnover of MPO and reduced structural stability of PRTN3 have been reported in CALR-null or CALR-FS-expressing cells in cell lines and patient samples^13, 14^. Consistent with this, a strong decrease in steady-state levels of MPO and PRTN3 was observed in cells lacking CALR or expressing CALR-FS (Fig. 4G). Together, these data demonstrate that the absence of functional CALR impacts both glycoprotein turnover and peptide editing by the PLC^12^, which may have significant ramifications on the presented peptide repertoire and thus the anti-tumor response.

**Figure 4.**
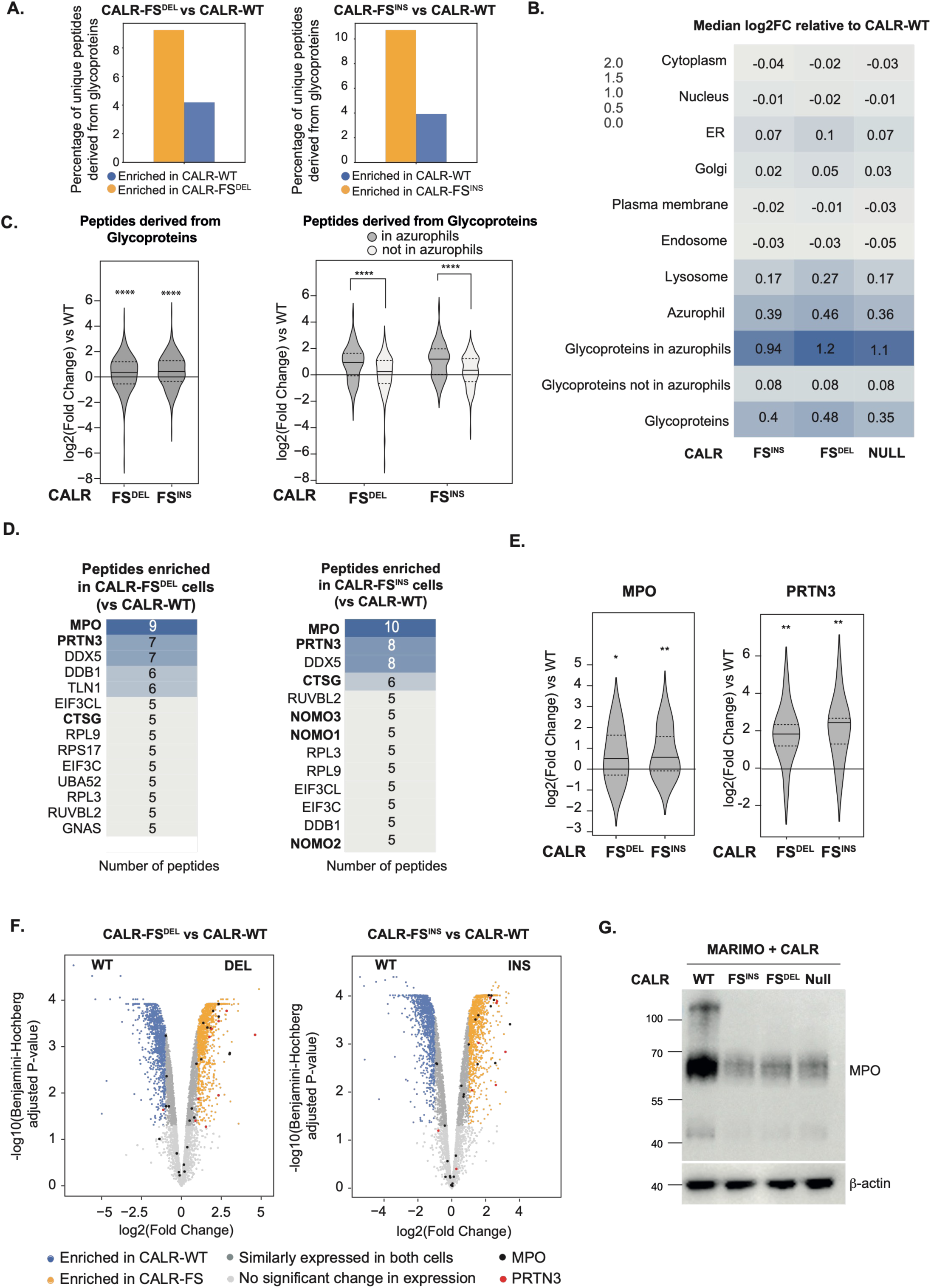
Comparison of the repertoire of peptides presented on cells expressing WT-Calreticulin and frameshifted mutant calreticulin. *A,* Percentage of glycoprotein-derived peptides enriched within the peptidome of CALR-FS^DEL^ vs CALR-WT cells (left), or CALR-FS^INS^ vs CALR-WT cells (right). *B,* Median log2 fold change (log2FC) in the abundance of peptides derived from the indicated subcellular compartments in CALR-Null and CALR-FS cells relative to CALR-WT cells. *C*, Impact of CALR mutation on the repertoire of peptides originating from glycoproteins (left) or glycoproteins in azurophils vs outside azurophils (right). Log2 fold changes (Log2FC) in peptide abundance were calculated by comparing the CALR-FS^DEL^ and CALR-FS^INS^ cells to WT cells. The line at 0 indicates reference to WT (no change). Distributions are shown as violin plots, with the median indicated by a solid black line and the 25th and 75th percentiles by dotted lines. Statistical analysis was performed using one-sample Wilcoxon signed-rank test (****, p<0.0001). *D*, Source proteins corresponding to peptides enriched in CALR-FS^DEL^ cells (left) and in both CALR-FS^INS^ cells (right). *E*, Impact of CALR mutation on the repertoire of peptides originating from glycoproteins (left), glycoproteins in azurophils (middle), and glycoproteins outside azurophils (right). Log2 fold changes (Log2FC) in peptide abundance were calculated by comparing the CALR-FS^DEL^ and CALR-FS^INS^ cells to WT cells. Distributions are shown as violin plots, with the median indicated by a solid black line and the 25th and 75th percentiles by dotted lines. Statistical analysis was performed using one-sample Wilcoxon signed-rank test (****, p<0.0001). *F,* Volcano plot illustrating the differential expression analysis comparing the peptidome of CALR-FS^DEL^ cells *versus* CALR-WT cells and the CALR-FS^INS^ cells *versus* CALR-WT cells. Light Gray dots are peptides whose expression is not significantly affected by the presence or absence of mutations in calreticulin. Dark gray peptides have fold change expression, which is significant, but comprised between 0.5 and 2, and therefore considered as unaffected by the dysfunction of CALR. Blue dots are peptides whose expression is at least twice lower on CALR-FS^DEL^ or CALR-FS^INS^ cells when compared to the CALR-WT. Yellow dots represent peptides whose expression is at least twice higher on CALR-FS^DEL^ or CALR-FS^INS^ cells when compared to the CALR-WT. Black dots indicate peptides derived from myeloperoxidase (MPO) and red dots correspond to peptides derived from proteinase 3 (PRTN3). *G,* Western blot showing the expression of MPO in the various cell lines with ß-actin was used as loading control (data is representative of 3 independent replicates).

### A subset of tumor-associated antigens derived from MPO and PRTN3 are immunogenic

Tumor associated antigens (TAAs) are non-mutant peptides expressed at elevated levels on tumor cells that may be targets for cancer immunotherapy^26, 27^. Given the CALR-FS-mediated changes in peptide abundance, we sought to identify potential TAAs induced by CALR-FS expression. We applied a more stringent threshold of ≥5-fold enrichment in peptide abundance and found 47 peptides common to both the CALR-FS^DEL^ and CALR-FS^INS^ expressing cells compared to CALR-WT cells (Fig.5A). Among the peptides overexpressed in both CALR-FS mutants, 4 were derived from PRTN3 and 3 were derived from MPO (Fig. 5B). To test whether any of these upregulated peptides could serve as immunogenic tumor-associated antigens in patients with MPN expressing CALR indel mutations, we curated a list of peptides and tested their ability to elicit T cell responses. Given their prominence in the altered immunopeptidome of CALR-FS expressing cells we focused primarily on peptides derived from MPO and PRTN3, while including a random sampling of peptides with varied expression patterns (Fig. S5A). We also tested an epitope derived from the C-terminal tail of CALR-FS (peptide mCALR), a neoantigen that was previously shown to elicit T cell responses in patients with MPN^28^. Notably, we did not detect any peptides derived from the mutant C-terminal tail of CALR-FS while CALR-derived peptides were detected in our MS analysis. To evaluate the immunogenicity of the selected peptides, naïve T cells from healthy donors (Fig. 5C) with at least one MHC-I allotype in common with Marimo cells (Fig. S5B) were primed *in vitro* and antigen-specific T cells were expanded. Assessing the frequency of activated T cells producing at least one effector cytokine (IFN-γ, TNF-α, and/or IL-2) showed that all six healthy donors responded to the pooled peptides (Fig. S5C). Upon deconvolution, we identified 7 peptides that elicited T cell responses (highlighted in red) in at least 4 of the 6 healthy donors (Fig. 5D, left). The previously reported immunogenic mCALR peptide also evoked T cell responses in 4 of the 6 HDs at a similar magnitude. Responses were observed in donors with both predicted strong and weak MHC-I binders with a wide range of FC values (Fig. 5D, right). We then tested the ability of the peptides to induce T cell responses in 4 patients with MPN expressing mutant CALR. Since MPN patient-derived T cells have been previously shown to be exhausted and express high levels of checkpoint receptors, including PD-1, the assay was carried out in the presence of anti-PD-1 monoclonal antibody to reinvigorate exhausted T cells^28, 29^. As MPNs are rare diseases and CALR-FS-positive patients are a subgroup, both patient recruitment and the cell numbers were limiting. We therefore prioritized testing peptides derived from PRTN3 in the analysis of the patient samples (Fig. 5E and S5D,E). The 4 peptides that stimulated T cells in at least 3 of the 4 patients are highlighted in red. The majority of the immunogenic peptides were derived from PRTN3, which is dependent on CALR for optimal folding. Further evaluation of antigen-specific IFN-γ secretion by ELISPOT for the PRTN3-derived peptides P8 and P9 were also showed their immunogenicity in accordance with the intracellular cytokine staining (Fig. S5F, G). Overall, the data show that a subset of non-mutant peptides differentially presented by cells expressing CALR-FS could elicit T cell responses, providing potential targets for immunotherapy.

**Figure 5.**
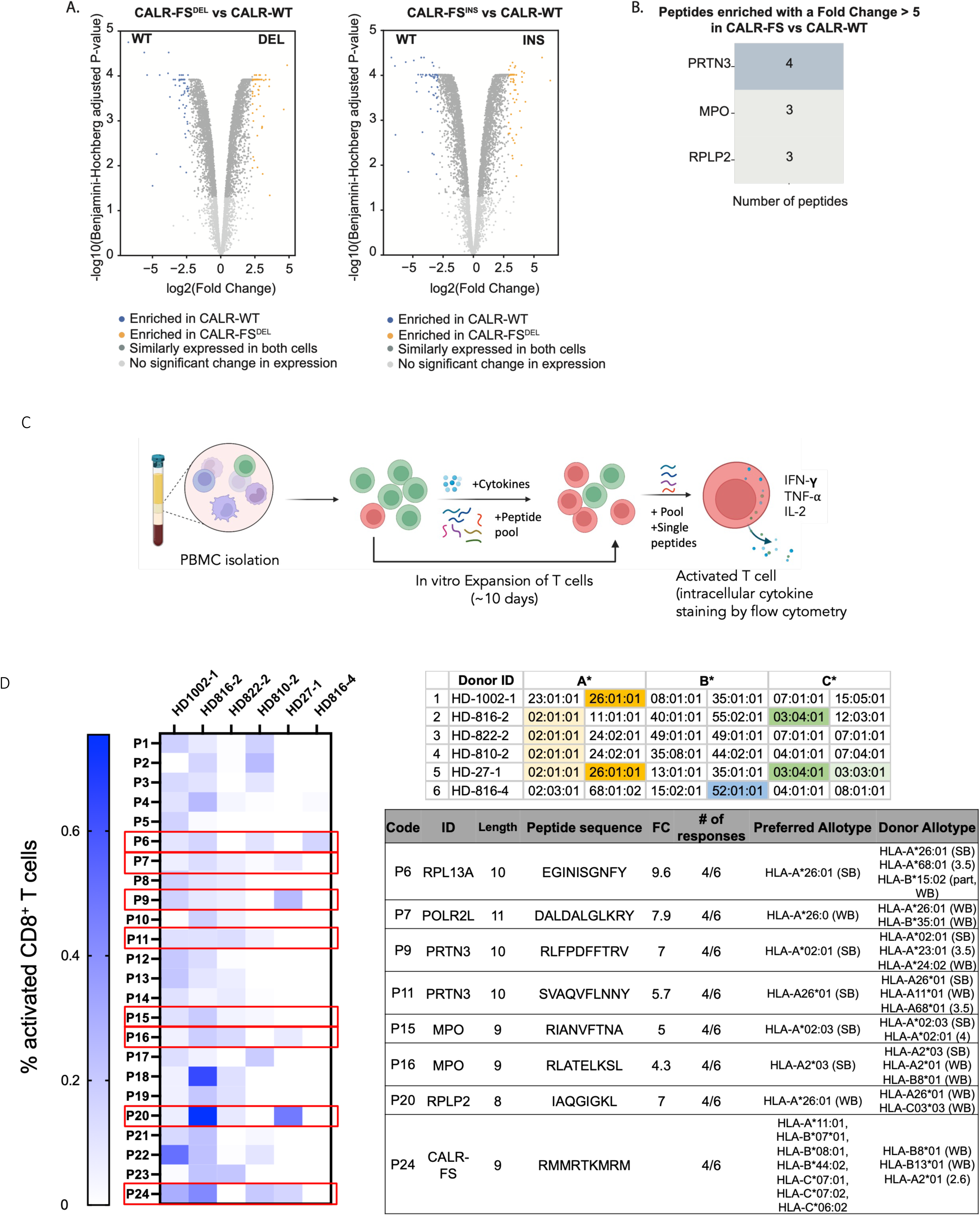
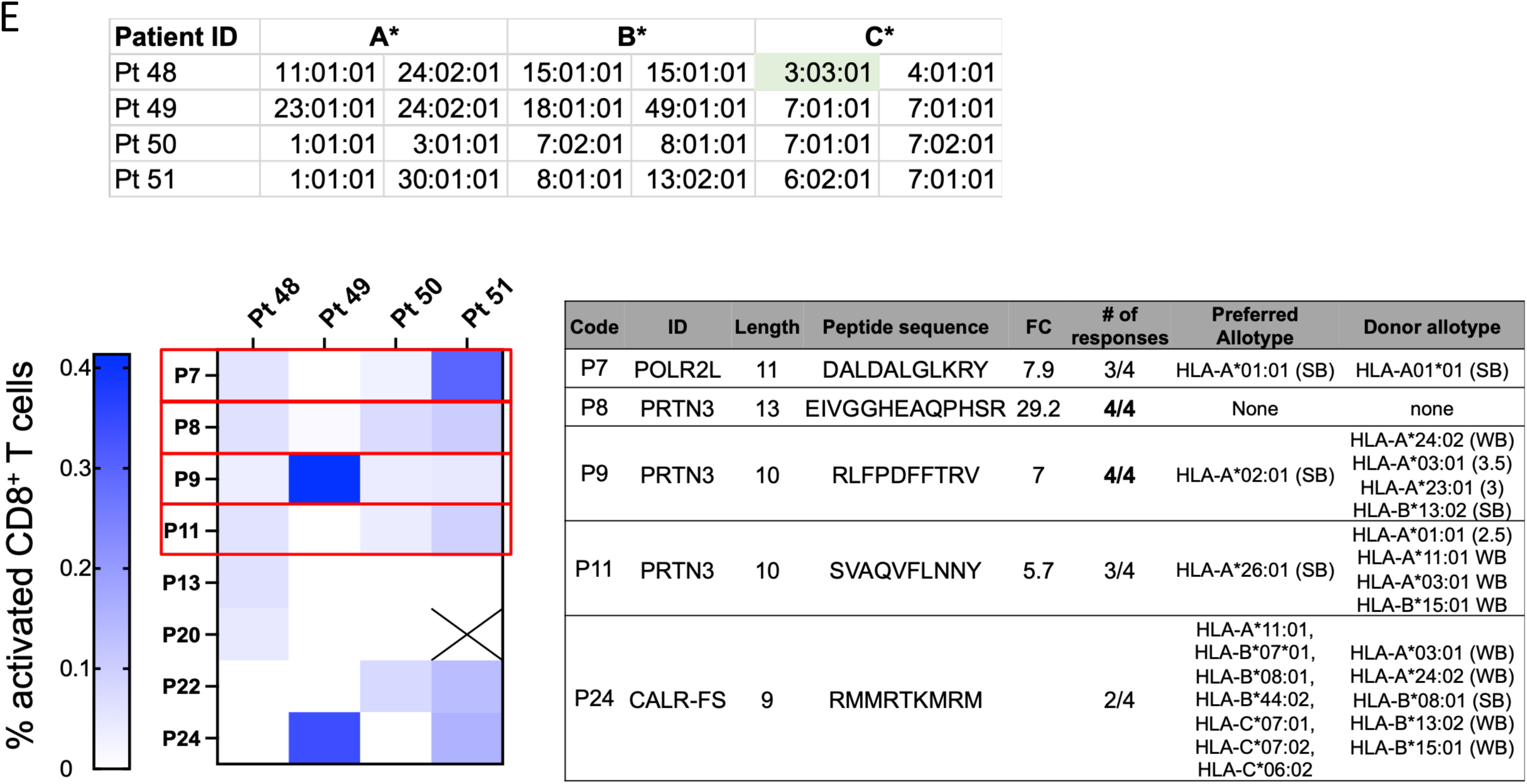
Identification and immunogenicity assessment of MHC-I bound peptides presented by CALR-mutant cells. *A,* Volcano plot illustrating the differential expression analysis comparing the peptidome of CALR-FS^DEL^ cells *versus* CALR-WT cells (left) and CALR-FS^INS^ cells *versus* CALR-WT cells (right). Light Gray dots are peptides whose expression is not significantly affected by the presence or absence of mutations in calreticulin. Dark gray peptides have fold change expression, which is statistically significant, but between 0.2 and 5. Blue dots are peptides whose expression is at least 5-fold lower on CALR-DEL or CALR-INS cells when compared to the CALR-WT. Yellow dots represent peptides whose expression is at least 5-fold higher on CALR-DEL or CALR-INS cells when compared to the CALR-WT. *B,* Source proteins of the peptides that are more than five-fold enriched in both CALR-DEL cells and CALR-INS cells (FC>5). *C,* Protocol followed for the assessment of antigen-specific T cells after *in vitro* priming and T cell expansion in response to stimulation with selected peptides. *D, Left* Activation of T cells (the sum of the frequency of cells producing IFN-γ, TNF-α, IL-2, or any combination thereof above DMSO control) in each healthy donor in response to the individual peptides, with peptides that evoked responses in at least 4 of the 6 donors highlighted in red. Data of biological duplicates is plotted with the exception of HD-27, which was performed only once. *D, Right* HLA-typing of the healthy donors (HD). Details of the peptides highlighted: the allotypes to which they are predicted to bind strongly and the presence of the allotype in the donor that may bind to the peptide. WB indicates weak binder (0.5 ≤ rank ≤ 2), SB indicates strong binder (rank < 0.5), number indicates the assigned rank and part = partial binding of the peptide. *E, Left* activation of T cells (the sum of the frequency of cells producing IFN-γ, TNF-α, IL-2, or any combination thereof above DMSO control) in each patient in response to the individual peptides, with peptides that evoked responses in at least 3 of the 4 donors highlighted in red. Data of technical duplicates is plotted as the experiment was done once. *E, Right* HLA typing of the patients and details of the peptides highlighted and the allotypes to which they are predicted to bind and the preference of allotype in the donor. WB indicates weak binder (0.5 < rank < 2), SB indicates strong binder (rank < 0.5), number indicates the assigned rank and “none” indicates no allotype is predicted to bind the peptide.

## Discussion

CALR impacts the innate and adaptive immune systems^2^, both of which mediate anti-tumor responses. CALR-FS, in addition to its well-established role in affecting innate immune responses^2^, is released by tumors and exhibits a paracrine immunosuppressive effect^30^. Here, we evaluate the influence of CALR on antigen presentation by MHC-I and demonstrate the importance of both its chaperone function and its role in antigen processing (Fig. 6). On ablating CALR expression, we primarily found quantitative differences in the peptides displayed, which included enhanced presentation of peptides derived from glycoproteins. Critically, the MPN-associated CALR mutant phenocopies the effects of CALR ablation. Importantly, 2 peptides, both derived from the myeloid-specific glycoprotein, PRTN3, were immunogenic in all the patient samples tested, which may provide an avenue for targeted immunotherapy.

**Figure 6.** Model for the mechanism by which immunogenic, tumor associated antigens are presented in cells expressing CALR-FS. *Top*, Newly synthesized glycoproteins are acted on the ER chaperons ERp57 associated with CALR-WT to generate a folded, functional protein with normal turnover rates. This generates peptides, which are then loaded onto MHC-I by a functional PLC where CALR-WT is present, resulting in a normal peptide repertoire presented on healthy cells. *Bottom,* CALR-FS is unable to associate with Erp57, compromising the folding of the newly synthesized glycoproteins causing its increased turnover. The greater number of peptides derived from such glycoproteins, combined with a defective PLC where CALR-FS does not stably associate with it, leads to an altered peptide repertoire presented on these cells. We observe a decrease in surface MHC-I expression but an increase in the presentation of tumor associated peptides (TAAs) primarily derived from glycoproteins of which some are immunogenic, such as those derived from proteinase3 (PRTN3).

MHC-I-associated peptides are primarily derived from intracellular proteins, particularly short-lived proteins (SLiPs) and defective ribosomal products (DRiPs)^31, 32^, and protein turnover correlates better with the MHC-I peptide repertoire than does protein abundance^24, 33^. CALR is an ER chaperone specifically involved in glycoprotein folding and its functional disruption in CALR-null and in CALR-FS-expressing cells results in increased turnover of many of its folding substrates^14^, which likely explains the enrichment of peptides derived from MPO and PRTN3 in the immunopeptidomes of these cells^24^. MPO is a microbicidal enzyme produced by polymorphonuclear leukocytes, and, consistent with our data in Fig. 4G, patients homozygous for the CALR-FS mutation display almost no accumulation of MPO in their granulocytes, attributed to its rapid turnover^13, 14^. PRTN3 is a myeloid-specific serine protease that degrades connective tissue to facilitate neutrophil transendothelial migration. The lack of chaperone activity of CALR-FS lowers its structural stability^14^, potentially increasing its turnover. Given that both chaperone activity and PLC function are compromised in cells expressing CALR-FS, we suggest a combinatorial effect on the peptide repertoire, and future studies will help dissect the relative contributions of each. Peptides derived from the mutant C-terminal tail of CALR-FS were not detected in our immunopeptidome analysis. NetMHCpan4.1-based analysis indicates that only 2 peptides (EEQRTRRMM and REACLQGW) from this region are predicted to bind weakly to HLA-B*40:03, an allotype highly dependent on a functional CALR for surface expression and peptide presentation, explaining the absence of these specific neoantigens.

Shapiro et al. have evaluated the contributions of the PLC components on antigen presentation of the allotypes in the haploid cell line HAP1, which share allotypes with Marimo cells, namely HLA-A*02:01, HLA-C*03:04 and the closely related HLA-B*40:01^7^. We analyzed their data and found no impact of CALR-null on HLA-B*40:01 (Fig. S6), in contrast with our data on HLA-B*40:03. The two allotypes differ only at residue 116, and unlike HLA-B*40:03, HLA-B4*0:01 does not exhibit tapasin dependence^5^, which may explain this difference. Here, we show that surface expression of HLA-B*40:03 and HLA-B*52:01 was highly dependent on tapasin and moderately on CALR. However, the frequency of peptides eluted from HLA-B*40:03 is dramatically impacted by CALR deletion while the repertoire of HLA-B*52:01 is only minimally affected. Interestingly, in the tapasin/CALR double knockout, the phenotype observed seems to closely mimic the loss of tapasin, suggesting tapasin plays a predominant role in this process although HLA-A*02:01 appears to be resistant to it. Comparison of the peptide repertoire and differential frequencies of peptides from cells lacking tapasin with the double knockout cells should provide further insight regarding the interplay between the PLC components, especially given the dual role of CALR as a PLC component and a chaperone.

We immunoprecipitated MHC-I for our analysis, which favors the recovery of molecules complexed with relatively high-affinity peptides – a process assumed to provide great predictive value. However, relying on these binding predictions to assign peptides to allotypes may confound the analysis when allotypes are rare or have similar binding motifs^34^. For example, the lack of CALR appears to improve the affinity of peptides bound to HLA-A*26:01. However, the 5-fold difference in rank observed when considering peptides with rank ≤2 is lost on increasing stringency of analysis to a rank ≤0.5. This may be due to an overlap in the binding motifs of HLA-A*26:01 and the other Marimo allotypes. Indeed, a majority of peptides predicted to bind with low affinity to HLA-A*26:01 appear to bind more strongly to at least one of the other Marimo HLA allotypes, especially HLA-C*03:03/04. This is a limitation when comparing peptide eluates from total MHC-I vs individual allotypes to identify neoantigens or tumor-associated antigens.

Mutant proteins in cancer cells are a source of potential neoantigens displayed by MHC-I, making them attractive targets for immunotherapy. However, disruption of antigen presentation to downregulate MHC-I expression to decrease CD8^+^ T cell recognition is a common mechanism of immune evasion. Accordingly, mutations in CALR, including CALR-FS, may compromise effective antitumor immunity by downregulating MHC-I expression ^35^. Indeed, while HLA class I alleles that effectively present CALR-FS-derived epitopes are underrepresented in the MPN patient population, they are not absent, suggesting that the downregulation permits tumor escape^36^. In instances where T cell responses to CALR-FS were identified in healthy donors, they were limited to CD4^+^ T cells^35^. Efforts to promote tumor recognition and elimination by CD8^+^ T cell responses in mutant CALR-positive MPNs are ongoing, including vaccine trials targeting the mutant CALR C-terminus^37, 38^ and future vaccines targeting heteroclitic HLA-A*02:01-binding mutant CALR-derived peptides^36^.

The use of TAA peptides that are non-mutant and cell type-specific as targets for immunotherapy has been studied in multiple disease contexts^6, 26, 39, 40^. We found a subset of our selected TAAs were immunogenic as tested in both healthy donors and patients with MPNs upon T cell priming *in vitro*. To evaluate whether the tested TAAs are presented on healthy cells, we queried the HLA Ligand Atlas, an extensive database of over 15,000 proteins and 90,000+ peptides bound by MHC-I allotypes^41^. Only P5, from PRPF8 (a pre-mRNA processing factor, FC-26) was identified, no TAAs from MPO or PRTN3 were presented in healthy individuals. These pMHC-I complexes therefore reflect surface epitopes that are likely unique or over-expressed on the surface of diseased cells, making them attractive targets for vaccination or antibody-based therapies.

In this study we evaluated the immunogenicity of a subset of these peptides *in vitro*. For T cell stimulation assays, we ensured a match of at least one of the Marimo HLA allotypes, which was possible for HLA-typed healthy donors (Fig.S5B). However, HLA-matching was not possible for samples freshly collected from patients although they were typed in parallel (Fig. S5D). Of the peptides that elicited T cell activation, a majority were derived from PRTN3 (Fig. 5D, E). Interestingly, even though an allotype expected to display a peptide was present in the tested individuals it didn’t always elicit a T cell response. For example, peptide P9 is predicted to bind strongly to HLA-A*02:01 and weakly to HLA-A*24:02 and while both allotypes are expressed by donor HD810-2, no T cell responses were detected (Fig. 7B, C). However, P9 elicited responses in all other donors that expressed HLA-A*02:01 or other allotypes predicted to bind to it (HLA-A*23:01 (weak binder) in HD1002-1; HLA-A*24:02, HLA-B*13:02, HLA-B*15:01 (all weak binders) or HLA-B*08:01 (strong binder) in the patients). There was no strong correlation between peptide immunogenicity and upregulation of peptide presentation or binding affinity in CALR-FS-expressing cells^42^. Peptides P8 and P9 were presented 29- and 7-fold higher, respectively, and were immunogenic in 4/6 of the healthy donors and these peptides along with P11 (5.7-fold enriched) were immunogenic in patients (Fig. 5E). While several peptides from MPO and PRTN3 are presented at higher levels in CALR-FS cells (Figs. 4D, 5B) only the PRTN3-derived peptides appear to be immunogenic in our analysis, suggesting that the protein from which the peptide was derived maybe a better indicator of immunogenicity. P5, which was expressed in healthy cells, was only immunogenic in 2 healthy donors.

In our study, only a small population of T cells were activated upon peptide stimulation, likely attributable to the lack of *in vivo* priming in healthy donors and the immunosuppressive environment in patients with MPN, even though we attempted to overcome the latter by using anti-PD1 antibodies. We were also unable to recruit patients that were homozygous for CALR-FS, and the presence of CALR-WT protein in patients may influence the peptide presentation and subsequent *in vivo* priming. Several factors impact T cell responses in an individual. For example, the combination of allotypes and their CALR dependencies may dictate which peptide is presented and by which allotype, especially in a patient with deficient PLC function as discussed earlier. The underlying principles of T cell recognition^43^, especially the impact of the peptide sequence on structural changes of MHC-I, are still being deciphered^44^. Further, the precursor T cell number, TCR-binding affinity and the tumor microenvironment (inflammatory for MPNs) may be shaped by past immunological history, as well as unique features of an individual’s immunopeptidome^42, 45, 46^. Thus, the seemingly low frequency of T cell responses observed is not unexpected. Similar results were seen on testing the immunogenicity of the mutant C-terminal peptide and the heteroclitic peptide derived from it^36^.

The immunogenic peptides from PRTN3 that we identified are both cell-lineage specific and not expressed on healthy cells; two crucial factors for the success of dendritic cell vaccinations using TAAs, which have limited success so far due to tolerance or cross-reactivity^40^. However, in instances where PLC function is disrupted, such as in cancers with inhibited TAP function, non-mutant peptides derived from signal sequences presented by HLA-A*02:01 are showing therapeutic promise^39^. Thus, follow up studies to validate our findings in patients will be essential. Combining peptide vaccination, anti-checkpoint blockade, and/or cytokine-based therapies may be successful strategies to specifically target these MPN cells.

Emerging therapeutic strategies for mutant CALR-driven myeloproliferative neoplasms (MPNs) include peptide vaccines^38^, monoclonal antibodies^47^, and bispecific antibodies^48^. In this study, we identify MPO- and PRTN3-derived peptides that are significantly over-represented on MHC-I in the context of CALR-FS expression in the neutrophil-like Marimo cells. Our findings expand the known repertoire of targetable surface antigens, offering a multi-pronged therapeutic framework that encompasses both non-immunogenic pMHC-I (for antibody targeting) and immunogenic peptides (for T cell recruitment). Given that megakaryocytes are a major population harboring the CALR-FS mutation, a future extension of the immunopeptidomic analysis to these cells could identify additional lineage-specific TAAs to more broadly target diseased cells in patients. Notably, this work represents the first demonstration of an ER chaperone shaping the immunopeptidome of human myeloid cells. As interest grows regarding the role of chaperones in disease pathogenesis, our results provide critical mechanistic insights for neoantigen discovery in tumors characterized by low mutational burdens, PLC dysfunction, or defective chaperone activity.

## Material and methods

### Cell lines used in the study

Marimo cells were a gift from Dr. Ross Levine (MSKCC) and were cultured Iscove’s Modified Dulbecco’s Medium (Gibco) supplemented with 5% fetal calf serum (Gemini) and 1% penicillin/streptomycin (Invitrogen). The generation of human B cell line 721.221 by γ-radiation of 721 cells has been described previously^5^ and do not express HLA-A/B and may express HLA-C/E/F^5^. These cell lines were grown in RPMI-1640 medium (Quality Biologicals) supplemented with 10% (v/v) FBS (Atlanta Biologicals) and 1X Penicillin-Streptomycin-L-Glutamine Mixture (Lonza). HEK293T cells used for lentivirus production were maintained in advanced DMEM (Gibco) supplemented with 10% FBS and 2mM L-glutamine (Gibco).

### Ablation of calreticulin expression in Marimo cells

CALR-null Marimo cells were obtained by lentiviral transduction of cells with the plasmid LentiCRISPRv2GFP encoding gRNA for CALR as described previously^49^ followed by sorting of by single cell sorting of GFP-positive cells (Sony SH800S) to generate clonal cell lines that lack CALR expression. Cas9 expression was eliminated by lentiviral transduction of cells with the plasmid pLX-sgRNA encoding gRNA to Cas9, followed by Blasticidin selection. Loss of Cas9 expression was further verified by western blotting. The Marimo cells spontaneously lost GFP expression at this stage. Lentiviral particles used above were generated in HEK293T cells transfected with the packaging vector pCL-Ampho (Imgenex) and the construct of interest using Transit®-Lenti (Mirus) in Opti-MEM (Invitrogen), followed by two rounds of transduction of the recipient cell line (Marimo) with 8 μg/mL Polybrene (Millipore). Cells stably expressing the desired construct were selected by fluorescence associated cell sorting (FACS) of GFP expressing cells.

### Generation of Marimo cell with CALR variants

In all cases, retrovirus was generated in 293T cells as described before^49^ and at least two rounds of retroviral transduction was carried out of the clonal Marimo cell line lacking CALR using 8 μg/ml polybrene (Millipore). Plasmids transduced were the empty vector (EV to generate CALR-null cell line), CALR-WT (Marimo CALR-WT) or the most commonly occurring type 1 CALR mutation in MPNs (52 bp deletion) to generate the CALR-FS^DEL^ or the most frequently occurring Type 2 mutation (5 bp INS) or CALR-FS^INS^ cell lines. Cell lines stably expressing the genes of interest were obtained by selection in complete medium supplemented with 2 µg/ml puromycin (Sigma)

### Generation of .221 cells deficient in tapasin or calreticulin

The Alt-R CRISPR-Cas9 system (IDT) was used to generate knockout of *TAPBP* and *CALR* genes in 721.221 (.221) cells. Predesigned single guide RNA, Hs.Cas9.CALR.1.AC or Hs.Cas9.TAPBP.1.AA, was mixed with Alt-R S.p. HiFi Cas9 Nuclease V3 to generate the ribonucleoprotein (RNP) complex according to the manufacturer’s protocol. The RNP complex was delivered to .221 cells by electroporation using the 4D-Nucleofector and the SF cell line kit (Lonza; program DS138). Single cell cloning was performed by limiting dilution. The CRISPR-ed cells were seeded in a 96-well plate at 0.5 cells per well in the RPMI media containing 20 % FCS, 2mM L-glutamine and 100 μg/mL ug/mL primocin. Each well also contained 10,000 γ-irradiated (100 Gy) .221 cells served as feeder cells. The CRISPR-Cas9-unduced mutations were confirmed by using generated Alt-R Genome Editing Detection Kit, Sanger sequencing and Western blotting. Double knockout of *TAPBP* and *CALR* was generated by sequential knockout of the two genes.

### Generation of .221 cells expressing select HLA allotypes

DNA fragments containing synthetically derived HLA alleles (LifeSct) were cloned into lentiviral transfer vector pLVX-SFFV-IRES-Puro^1^ using NEBuilder HiFi DNA assembly kit (New England Biolabs). The expression cassette encoded ZsGreen linked via self-cleaved P2A peptide to HLA with a FLAG-tag inserted between the allotype-specific signal peptide and the mature protein. The transfer plasmid, envelope (pCMV-VSVG; Addgene) and packaging (psPAX2; NIH AIDS Reagent Program) plasmids were transfected into HEK293T cells using TransIT-Lenti Transfection Reagent (Mirus Bio). Lentiviral supernatant was collected after 48 hours and used to transduce .221 cells by spinfection at 500 x g for 2 hours. The .221-transductants were selected using 0.25 μg/mL puromycin.

### Immunoblotting

Cell lysates were prepared by directly lysing an equal number of cells in 2% Laemmli sample buffer in Figure 1. In Figure 5, cells were lysed for 20 min in Tris 50mM NP40 0.1% on ice, and post-nuclear supernatants were collected and quantified using BCA protein assay kit (ThermoFisher Scientific). Proteins were separated by SDS-PAGE followed by Western blot analysis. In figure 1, blots were probed with primary antibodies (FMC75 (ADI-SPA-601, Enzo Life Sciences), α-CRT-FS specific to the mutant C-terminal tail^49^, and HC10 (Western blotting)^50^, Rat anti-human GRP94 (ADI-SPA-850, Enzo life sciences) and anti-human tapasin antibody R.Gp48N^51^) diluted in TBST (TBS+ 0.1% Tween20) + 2.5% BSA overnight at 4 °C. In figure 4, blots were probed with primary antibody against myeloperoxidase (81610-1-RR, Proteintech), Proteinase 3/Myeloblastin (MAB6134, Biotechne) or *β*-actin rabbit (5125S, HRP-linked antibody, Cell signalling) diluted in PBST (PBS+ 0.1% Tween20) + 5% FBS overnight at 4 °C. Blots were then incubated with secondary horseradish peroxidase-conjugated antibodies (Jackson ImmunoResearch) in TBST + 0.5% BSA or PBST + 5% milk for 1 h at RT, developed using SuperSignal West Pico PLUS chemiluminescent substrate (ThermoFisher Scientific), and analyzed by the Chemidoc MP Imaging System (Bio-Rad) or the Vilber Fusion FX. Blots were stripped and re-probed following treatment with RestoreTM PLUS (Invitrogen) Western blotting stripping buffer according to the manufacturer’s instructions. Data are representative of experiments carried out with at least three biological replicates.

### PLC immunoprecipitation

Immunoprecipitation of tapasin was carried out as described previously (REF). Briefly, cells were incubated in lysis buffer (1% digitonin (Calbiochem) in TBS + protease inhibitors (EDTA-free Protease Inhibitor Cocktail (Roche) + 2 mM CaCl_2_) at 4°C for 1 h. Clarified lysates were then either prepared for SDS-PAGE by the addition of Laemmli sample buffer or immunoprecipitated with anti-human tapasin antibodies PaSta^52^ for 1 h at 4 °C. After three washes in 0.1% digitonin lysis buffer and elution in nonreducing sample buffer, Laemmli sample buffer was added to the eluates, and the immunoprecipitates were separated by SDS-PAGE followed by western blotting. Input and lysates were run on two gels, as it was not feasible to strip a single blot several times to probe with the five different antibodies used in the analysis.

### Flow cytometry

Expression of overall MHC-I levels (anti-human HLA ABC (W6/32) conjugated to A-647 (MCA81A647, BIO-RAD) and specific allotypes (BB7.2 for HLA-A2^53^, HLA A25,26 IgM biotinylated conjugated monoclonal antibody (BIH0048, One Lambda, ThermoFisher), monoclonal antibody 4E for HLA-B allotypes^54^ in Marimo cell variants was carried out by sequentially staining cells with primary and fluorescently labeled secondary antibody (Invitrogen), unless the primary antibody was fluorescently labeled. Fluorophore-conjugated streptavidin (S21388, Invitrogen) was used or the biotinylated antibody. Antibodies were diluted in FACS staining buffer (PBS+0.5% BSA+ 0.02% Sodium azide), incubated with cells for 1 h at 4 C followed by 3 washes with FACS buffer. Analysis was carried out on FACS Calibur (BD Biosciences), FlowJo software (Becton Dickinson) and Prism v9.10 (Graphpad). Live cells were distinguished from dead by staining with propidium iodide. HLA expression in .221 cell line derivatives was performed using anti-FLAG antibody (clone L5; Biolegend) on three different days, with one day intervals. Estimation of HLA expression levels involved several adjustments to the obtained normalized MFI values: 1) background MFI of cells transduced with empty vector (i.e. no HLA insert) were subtracted; 2) MFI values were normalized to the average MFI across samples to adjust for daily instrumental variation; 3) MFI values were normalized to the level of ZsGreen to adjust for the level of transduction.

Activation of T cells was assessed by flow cytometry by staining for CD3 (FITC, SK7, Biolegend), CD4 (BV 785, RPA-T4, Biolegend), CD8 (APC, RPA-T8, Biolegend), IFNγ (PE, B27, Biolegend), TNFa (PE/Cyanine 7, Mab11, Biolegend), IL-2 (BV 605, MQ1, Biolegend). For the distinction of live and dead cells, LIVE/DEAD™ Fixable Aqua Dead Cell Stain Kit by ThermoFisher was used. Intracellular staining was performed using BD Cytofix/Cytoperm™ reagents according to manufacturer’s protocol. Data was acquired using Attune NxT Flow Cytometer (ThermoFisher Scientific) and the results were analyzed using FlowJo v 10.8.1 (Becton Dickinson) and Prism v9.10 (Graphpad). Total T-cell activation was calculated as the sum of cells producing IFN-γ, TNF-α, IL-2, or any combination thereof. Any frequency of cells over the DMSO control was considered a positive response.

### Generation of Antibody-crosslinked Beads

W6/32 monoclonal antibody was purified from the supernatant of hybridoma HB-95 cells (ATCC) grown in CELLine™ CL 1000 bioreactor (VWR cat#392-1007) with IMDM medium supplemented with 10% Ultra-low IgG FBS ( Gibco 16250-078), Penicillin and Streptomycin(100U/ml each) (ThermoFisher Scientific cat# 15140122), 2 mM glutamax (ThermoFisher Scientific cat#35050038) and IL6 (10^3^U/ml)( SinoBiological cat# 50136-MNAE). Antibody was purified using HiTrap™ Protein G HP Cytiva columns (ThermoFisher Scientific cat#11778438). Purified antibody was transferred to Phosphate buffer saline (PBS) using Zeba™ Spin Desalting Columns 7K (ThermoFisher Scientific cat#89892). Antibodies were then cross-linked to Recombinant Protein A-Sepharose™ 4B beads (ThermoFisher Scientific cat#101141) at a concentration of 5 mg of antibodies per 1 ml volume of beads. Briefly, antibodies were incubated for 2 h with the Protein-A beads at room temperature, beads were then washed and chemically cross-linked by addition of 20mM dimethyl pimelimidate dihydrochloride (Sigma-Aldrich) in 0.1 M Sodium Borate buffer pH 9 (Sigma-Aldrich) for 60 min. The reaction was then quenched by incubating the beads with 0.2 M ethanolamine pH 8 (Sigma-Aldrich) for 2 h. Cross-linked beads were then washed in PBS and stored at 4°C until use.

### Peptide elution

For each of the Marimo cell line variants, cell pellets of three independent biological replicates were collected, washed twice in cold PBS and frozen in liquid nitrogen. Frozen pellets were left at -80°C until processing. HLA-I-peptide purification was performed according to^19^. For each cell line, 3 biologically-independent cell pellets were lysed at 4 °C for 1 h in ice-cold PBS-based lysis buffer containing 0.25% sodium deoxycholate (302-95-4, Sigma-Aldrich), 1 mM EDTA (78430, ThermoFisher Scientific), 1:100 Halt Protease Inhibitors (78430, ThermoFisher Scientific,), 1 mM Phenylmethylsulfonyl fluoride (P7626, Sigma-Aldrich) and 1% octyl-β-glucopyranoside (28310, ThermoFisher Scientific). Lysis buffer was added to the cells at a concentration of 1 × 10^8^ cells/ml. Lysates were cleared by centrifugation with a table-top centrifuge (Eppendorf Centrifuge, Hamburg, Germany) at 4 °C at 21,000 g for 30 min. Post-nuclear supernatants were collected from each lysate and an identical volume of each lysate, corresponding to 200 million cells added to 200 μl of W6/32-cross-linked protein-A beads. HLA-class I complexes were immunoprecipitated for 1 hour by rotating the beads-containing lysate at 4°C. Beads were washed 3 times with 1ml lysis buffer, then transferred to Pierce™ Spin Columns - Snap Cap (69725, ThermoFisher Scientific) and washed extensively as follows: 3 times in 0.6 ml of 150 mM sodium chloride (NaCl) in 20 mM Tris-HCl pH 8.3 times in 0.6 ml of 400 mM NaCl in 20 mM Tris-HCl pH 8, 3 times in 0.6 ml of 150 mM sodium chloride (NaCl) in 20 mM Tris-HCl pH 8 and 3 times in 0.6 ml of 20 mM Tris-HCl pH 8. Beads were then eluted in 2 X 0.6ml 1% Trifluoroacetic acid (TFA) and the eluate was separated on 50 mg Sorbent Sep-Pak tC18 1 cc Vac Cartridge (WAT054960, Waters). First, the columns were conditioned with 1 ml of 80% ACN in 0.1% trifluoroacetic acid (TFA) and then with 2 x 1 ml of 0.1% TFA. TFA-eluted sample was then loaded on the seppak column by gentle vaccum aspiration and washed twice in 1ml 0.1% TFA. Thereafter, the peptides were eluted with 500 μl of 30% ACN in 0.1% TFA. The HLA class I heavy chains and the β2m molecules were recovered from the column with 500 μl of 80% ACN in 0.1% TFA. Recovered HLA-I peptides were dried using vacuum centrifugation (Concentrator plus Eppendorf) and stored at −80 °C.

### Mass spectrometry analysis

Before MS analysis, the peptide samples were re-suspended in 10 μl of aqueous solution containing 0.1% (v/v) trifluoroacetic acid and 2% ACN and 4 μl of the sample were injected in liquid chromatography-tandem MS (MS/MS) with an UltiMate 3000 RSLCnano system (Thermo Fisher Scientific) connected in-line to an Orbitrap Fusion Lumos Tribrid mass spectrometer (Thermo Fisher Scientific). Two technical replicates were performed per biological replicate. Peptides were directly loaded onto a reversed-phase trap column (Acclaim PepMap 100; 0.3 × 5 mm, C18, 5 μm, 100 A; Thermo Fisher Scientific) at 10 μl/min with aqueous solution containing 0.1% (v/v) trifluoroacetic acid and 2% ACN. After 3 min, the trap column was set on-line in backflush mode with a reversed-phase analytical column (Acclaim PepMap RSLC; 0.075 × 250 mm, C18, 2 μm, 100 A; Thermo Fisher Scientific). Solvent A was HPLC grade water with 0.1% (v/v) formic acid (FA), and solvent B was HPLC grade 80% ACN with 0.1% (v/v) FA. Separations were performed by applying a linear gradient of 4–35% solvent B over 80 min, followed by a linear gradient of 35–60% solvent B over 25 min, followed by a washing step (10 min at 95% solvent B) and an equilibration step (25 min at 4% solvent B) at a constant flow rate of 300 nl/min.

For mass analysis of HLA-I peptidomics, intact peptides were detected in the Orbitrap at a resolution of 120,000 over a scan range 250-1600 m/z with an AGC target of 4 × 10^5^ ions and a maximum injection time of 50 ms. A data-dependent procedure of MS/MS scans was applied for the top precursor ions. The total cycle time was set to 3 s. Precursor ions were accumulated with a 1.2 m/z isolation window and their HCD fragmentation was performed at normalized collision energy of 28. Fragment ions were transferred to the Orbitrap at a resolution of 30,000 with an AGC target of 5 × 10^4^ ions and a maximum injection time of 120 ms. In case of assigned precursor ion charge states of four and above, no fragmentation was performed. The dynamic exclusion of precursor ions from further selection was set for 20 s.

### Database search

Mass spectrometry database searches were performed using two distinct search tools: Maxquant version 1.6.1.0, which uses Andromeda and searchGui3.3.17, set to use the X! Tandem, MS-GF+, OMSSA and Comet search engines. The Uniprot database used corresponds to the human proteome (UP000005640) database (42454 entries August 2023 – Swissprot reviewed with isoforms) to which sequences corresponding to the CRT-INS and CRT-DEL were added. Search was also performed against a file containing 113 frequently observed contaminants. N-terminal acetylation (42.010565 Da) and methionine oxidation (15.994915 Da) were set as variable modifications. Both search engines were run with identical principal search parameters. Sequence matches were limited to 8 to 20 amino acids (a.a.), with a maximum peptide mass of 4600 Da. The main search peptide tolerance was set to 4.5 ppm, while the MS/MS tolerance was set to 20 ppm. The enzyme specificity was set to unspecific and the false discovery rate (FDR) to 0.01. The peptide identification data obtained from SearchGUI were then interpreted and preprocessed using PeptideShaker 2.0.31. moFF was then used to extract MS1 intensities from the mass spectra, using the “match between runs” option, allowing matching of identifications across replicates. The following parameters were used for the moFF analysis: tolerance 4.5ppm, xic_length: 4, retention time peak window: 0.2, retention time peak window match: 0.4.

### Data analysis

Data were processed with Python (version 3.10). The peptides identified by both search engines were filtered to remove any shorter than 8 amino acids and longer than 14 amino acids, those bearing post-translational modifications (methionine oxidation or N-acetylation), and low-quality peptides. The “peptides” and “evidence” MaxQuant were used as output tables. Maximum Posterior Error Probability was set to 0.1 and the minimal andromeda score to 60. Peptides matching to the reverse and contaminants databases were filtered out. For the SearchGui analysis, after loading the research files obtained from the X! Tandem, MS-GF+, OMSSA and Comet search engine to PeptideShaker, we exported the default PSM report as txt files. These PSM report files were used for the quantifications with the moff analysis package. Only peptides common to the searchGui indentification and Maxquant identification were further considered in the analysis. The values of peptide intensities obtained from the moff algorithm were log2-transformed and median normalized using the “center.median” method in python. Mean of the technical replicates were performed for each peptide for each biological replicate. When a peptide was quantified in only one of the two technical replicates, its final quantification was based solely on the value from the replicate in which it was detected. Statistical analysis were performed in R using the limma package. Pairwise differential analyses were performed independently for six predefined comparisons. For each comparison, only samples belonging to the two conditions under investigation were included. Peptides were retained for statistical analysis only when at least two valid measurements were available in each of the two compared conditions. P-values from all six comparisons were adjusted for multiple testing using the Benjamini–Hochberg correction. Peptides were considered absent in a condition when it was not detected or detected only once in the 3 biological replicates. MHC peptide binding was predicted using NetMHCpan4.1^55^. The threshold for binding was set to a rank score of 2, which corresponds to the top 2% of predicted peptide-HLA-I binders for a given allotype^56^. This threshold includes both weak (rank between 0.5 and 2) and strong binders (rank ≤0.5). Protein subcellular localizations were extracted from the Uniprot database^25^.

### Statistical analysis and multiple testing corrections

Statistical significance was defined at an adjusted p-value of < 0.05. Quantitative values between two independent datasets were compared using the Mann–Whitney U test in Python (version 3.9) using the SciPy library. Selected peptide log2 fold-change values were compared against a theoretical median of 0 using a one-sample Wilcoxon signed-rank test.

### Use of human samples

The use of patient specimens was approved by Institutional Review Boards at Mount Sinai (GCO# 16-1677). All patients provided written informed consent prior to study initiation. Patients’ blood samples were processed and provided by the Hematological Malignancies Tissue Bank (HMTB, Icahn School of Medicine, New York, NY). Healthy donor specimens were procured from the New York Blood Center as leukopak. Mononuclear blood cells were isolated via Ficoll-Paque density gradient. PBMCs were cryopreserved in human serum containing 10% DMSO.

### HLA Typing of donor samples

Genomic DNA was extracted from patients’ PBMCs using DNeasy Blood &Tissue Kit (Qiagen, Hilden, Germany). Sequence-based HLA-I genotyping was performed by Histogenetics (Ossining, New York) at 3x high resolution typing.

### Peptides used in the study

Custom peptide libraries and positive control peptides (CEFT libraries: peptides derived from **C**ytomegalovirus (CMV), **E**pstein-Barr virus (EBV), **F** – Influenza virus (Flu) and **T** – Tetanus toxin) were synthesized by GenScript (USA/China) at >85% purity, as determined by high performance liquid chromatography. Lyophilized peptides were resuspended in DMSO at 10 mM concentration.

| **No** | **Peptide ID** | **Peptide Sequence** | **Purity** |
|---|---|---|---|
| 1 | EIF3E | KEIYNEKELL | 93.6 |
| 2 | CALR | TLIVRPDNTYEV | 95.5 |
| 3 | DCD | ESVGKGAVHDVKDV | 94.3 |
| 4 | HMGCR | FLSDAEIIQL | 86.8 |
| 5 | PRPF8 | EIITSTTSNY | 93.9 |
| 6 | RPL13A | EGINISGNFY | 97.3 |
| 7 | POLR2L | DALDALGLKRY | 94.1 |
| 8 | PRTN3-2 | EIVGGHEAQPHSR | 85.2 |
| 9 | PRTN3-1 | RLFPDFFTRV | 85.2 |
| 10 | PPIB | LLLPGPSAA | 92.9 |
| 11 | PRTN3 | SVAQVFLNNY | 89.1 |
| 12 | IRAK3-1 | VLDDPKHIQL | 98.4 |
| 13 | MPO | AVLGEVDTSL | 96.8 |
| 14 | MPO | AQISLPRII | 98.1 |
| 15 | MPO | RIANVFTNA | 86.4 |
| 16 | MPO | RLATELKSL | 92.4 |
| 17 | EEF2 | HIIAGAGEL | 99.8 |
| 18 | CTSG | GEIIGGRESRP | 94.7 |
| 19 | PRTN3-4 | LLLSGAARA | 92.6 |
| 20 | RPLP2 | IAQGIGKL | 95.4 |
| 21 | MPO | SVDPRIANV | 98.4 |
| 22 | RPL31 | VTYVPVTTFKNL | 93.6 |
| 23 | HEATR5B | SVIDASVALF | 93.2 |
| 24 | CALR-FS | RMMRTKMRM | 90.5 |

### T Cell immunogenicity assay

A previously published protocol was used to measure antigen-specific T cell responses^57^. Briefly, cryopreserved PBMCs were quickly thawed at 37°C water bath and resuspended in X-VIVO^®^15 media (LONZA) containing DNAse-I (Sigma Aldrich, 10ug/mL). Cells were seeded at 1x10^5^ cells/well and were stimulated with a cytokine mixture of Flt3-L (R&D Systems, 50 ng/mL), IL-4 (R&D Systems, 500 IU/mL) and GM-CSF (Leukine Sargramostim, Sanofi, 1000 IU/mL) in X-VIVO^®^15 media (LONZA) to support the maturation of antigen-presenting cell subsets. After being cultured for 24 hours at 37°C, cells were supplemented with adjuvants to activate antigen-presenting cells, namely ultrapure LPS (Invivogen, 100 ng/mL), R848 (Invivogen, 10 µM), and IL-1B (R&D Systems, 10 ng/mL) in X-VIVO^®^15 media together with pooled peptides to prime/stimulate and expand antigen-specific T cells. All test peptides were used at a 1 μM final concentration, CEFT peptides were used at 0.6 μM and an equal volume of DMSO was used for background measurements. Where indicated, anti-PD-1 monoclonal blocking antibodies (Purified NA/LE Mouse anti-human PD-1, BD Biosciences, 10 μg/mL) or the same concentration of isotype control, mouse IgG1 was added to the culture. Starting the day after, the cells were fed with IL-2 (R&D Systems, 10 IU/mL), IL-7 (R&D Systems, 10 ng/mL) and IL-15 (Peprotech, 10 ng/mL) in RPMI media containing 10% pooled human serum (GeminiBio) (R10 media). Cells were fed every 2-3 days. After 9-10 days in culture, cells were harvested and all replicate wells for each group were pooled. After washing with R10 media, cells were re-seeded at 2x10^5^ cells/well in duplicates in 96-well U-bottom plates and re-stimulated with peptides in the presence of anti-CD28 (1 ug/ml), anti-CD49d (1 ug/mL), Golgiplug (Brefeldin A, BD Biosciences, 11uL/mL) and Golgistop (Monensin, BD Biosciences, 7.33 uL/mL) for 8 hours. Stimulation with PMA (Sigma-Aldrich, 50ng/mL) and ionomycin calcium salt (Sigma-Aldrich, 1 ug/mL) was performed as a positive control. Surface and intracellular staining were performed. Activated T cells were defined as cells expressing at least one effector cytokine (IFN-γ, TNF-α, and/or IL-2). The frequency of these cells was determined by subtracting the values obtained after DMSO stimulation from the values obtained after re-stimulation with the test peptides. Negative values were set to zero.

### IFNγ enzyme-linked immune absorbent spot (ELISPOT) assay

IFNγ ELISPOT assays were performed using 96-well Multiscreen Filter Plates (Millipore Sigma) coated with 4 ug/mL anti-human IFNγ monoclonal antibody (1-D1K, unconjugated, Mabtech) in coating buffer (BupH Carbonate-Bicarbonate Buffer Pack, ThermoFisher Scientific) overnight at 4°C. Plates were washed with RPMI media (RPMI-1640, ThermoFisher) and blocked with R10 for at least 1 hour at 37°C. 1*10^5 or 2*10^5 cells were cultured per well and pulsed with peptides (1 uM) in R10 media containing anti-CD28 and anti-CD49d antibodies at a final concentration of 1 ug/mL and were then incubated overnight at 37°C. Plates were rinsed with PBS containing 0.05% Tween-20 and then 1 ug/mL anti-human IFNγ mAb (7-B6-1-Biotin, Mabtech) was added, followed by Streptavidin-AP conjugated (Millipore Sigma). After rinsing, SigmaFast BCIP/NBT 5-bromo-4-chloro-3-indolyl phosphate/nitro blue tetrazolium (B5655, Sigma Aldrich) was used to develop the plates. The spots were imaged, counted and quality controlled using ELISPOT plate reader (Cellular Technology Ltd). The spot numbers were normalized by subtracting matched DMSO control values from peptide-stimulated values and negative values were set to zero.

## Acknowledgments

This study was supported by the Tisch Cancer Center Hematological Malignancies Tissue Bank (HMTB) at the Icahn School of Medicine at Mount Sinai. The authors thank Susan Mitchell and Rodrigo Galicia Pereyra for technical help, Anisha Zaveri, PhD, for scientific discussions, and RuthMabel Boytz for critical reading of the manuscript.

## Author Contributions

NA: Conceptualization, Data curation, Formal analysis, Funding acquisition, Investigation, Methodology, Project administration, Resources, Validation, Visualization, Writing - Original Draft, Writing - Review & Editing; NV: Data curation, Formal analysis, Funding acquisition, Investigation, Methodology, Resources, Software, Validation, Visualization, Writing - Review & Editing; CCB: Data curation, Formal analysis, Investigation, Methodology, Resources, Validation, Visualization, Writing - Review & Editing; AB: Data curation, Formal analysis, Investigation, Methodology, Resources, Writing - Review & Editing; LV: Data curation, Formal analysis, Investigation, Methodology, Validation, Visualization; VS: Formal analysis, Methodology; SN: Formal analysis, Methodology; MM: Formal analysis, Methodology MC: Funding acquisition, Resources, Supervision, Writing - Review & Editing; NB: Funding acquisition, Resources, Supervision; BE: Funding acquisition, Resources, Supervision; PC: Conceptualization, Funding acquisition, Resources, Supervision, Writing - Review & Editing.

## Data and Code Availability Statement

DDA-MS peptidomique datasets of the MARIMO cells are accessible from the MassIVE repository (RRID:SCR_013665). Code is available for peer review on Code Ocean

---

**Fig S1.**
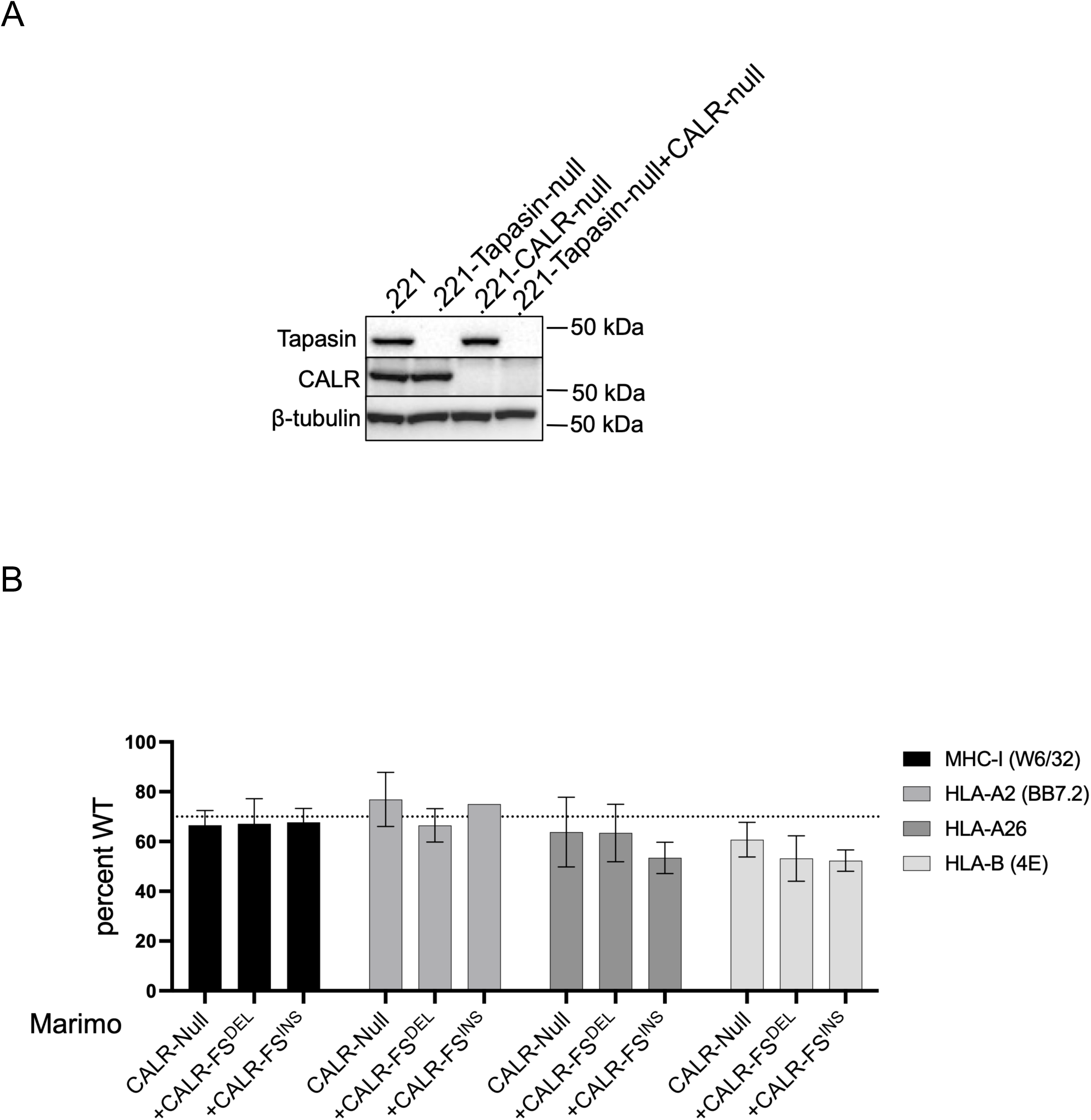
*A,* Western blot analysis to verify the knockout of tapasin (Tapasin-null), calreticulin (CALR-null) and tapasin and calreticulin (Tapasin-null+CALR-null) in .221 cells. *B,* Surface expression of the various MHC class I allotypes expressed by the Marimo cell variants, measured as a percentage of the CALR-WT expressing cells as measured by flow cytometry.

**Fig S2.**
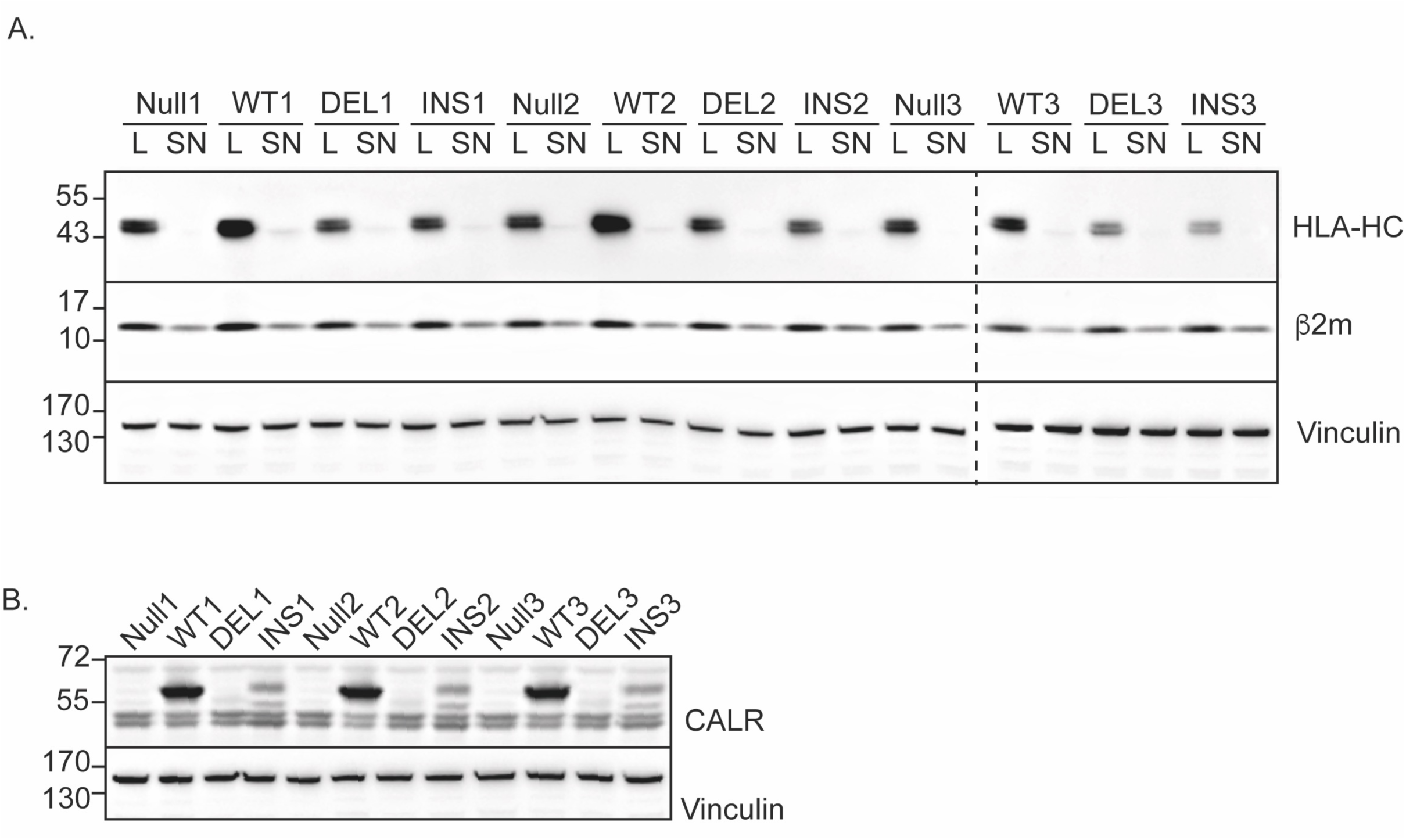
Western blot analysis to verify *A,* the efficiency of MHC-I immunoprecipitation, L: Lysate, SN: supernatant of the immunoprecipitation, HLA-HC: HLA heavy chain. *B,* the expression of CALR in the different Marimo cell line variants. Vinculin was used as loading control.

**Fig S3.**
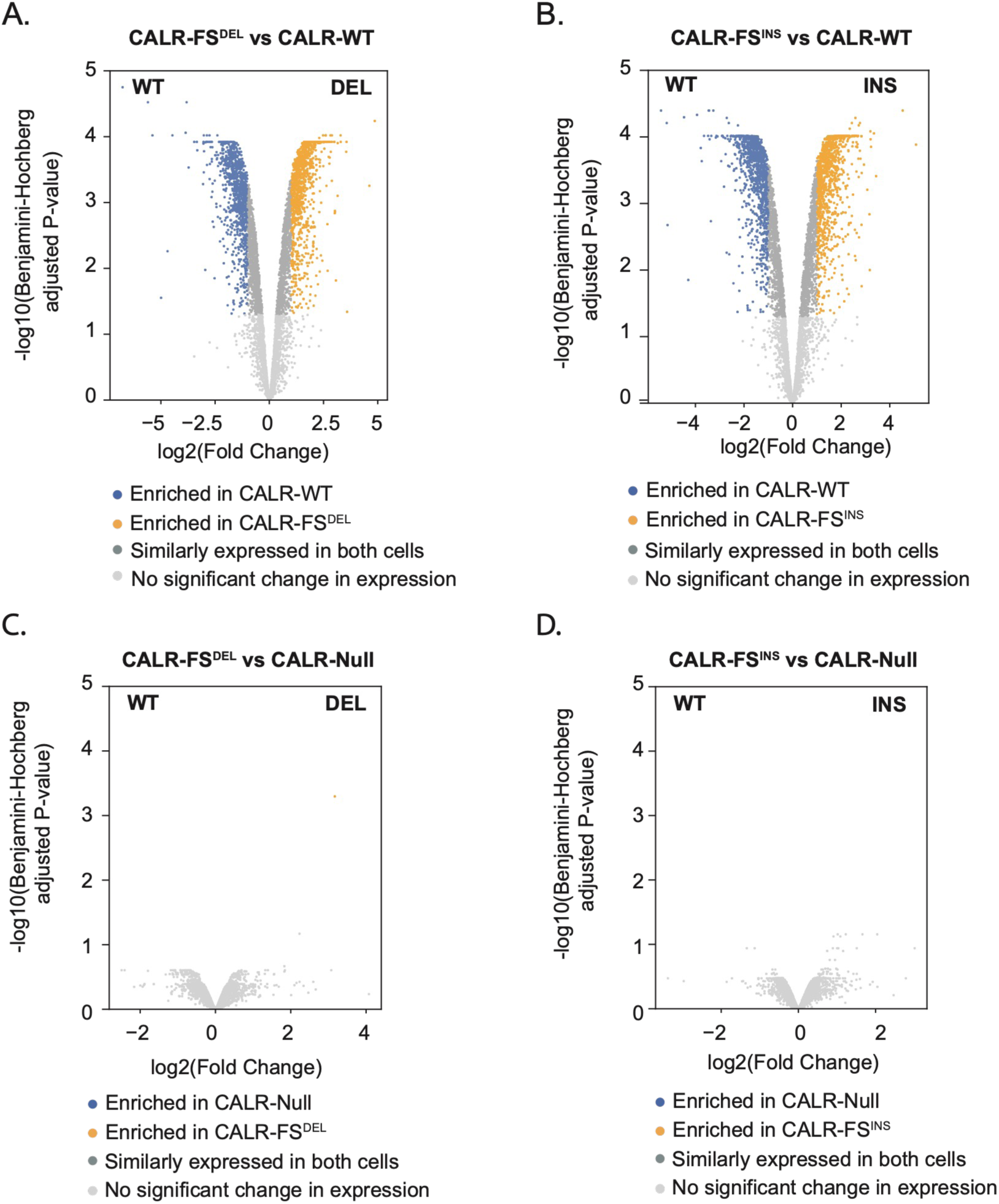
Volcano plots illustrating the differential expression analysis comparing the peptidome of *A,* CALR-DEL cells *versus* CALR-WT cells; *B,* the CALR-INS cells *versus* CALR-WT cells; *C,* the CALR-Null cells *versus* CALR-DEL cells; *D,* the CALR-Null cells *versus* CALR-INS cells.

**Fig S4.**
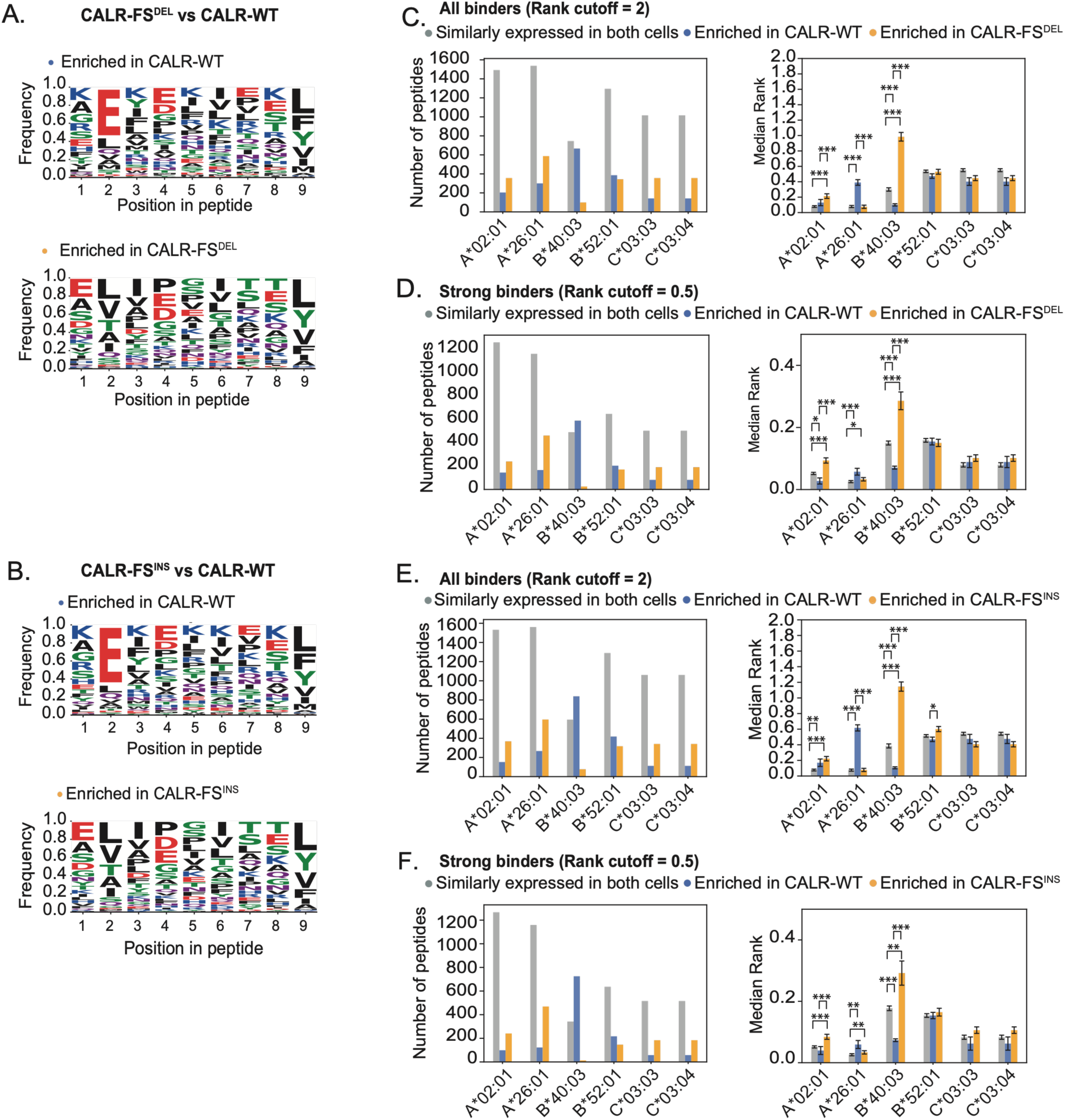
HLA-binding properties of the peptides enriched in both CALR-FS mutants compared to CALR-WT cells. Amino acid frequency at the positions P1 to P9 of the 9-mer peptides more abundant in *A,* CALR-DEL (*top*) and *B,* CALR-INS (*top*) cells, and less abundant in the *A,* CALR-DEL (*bottom*) and *B*, CALR-INS (*bottom*) cells when compared to the CALR-WT. *C,E,* Analysis of all peptides considered binders (threshold rank lower than 2) *left,* number of peptides binding to the indicated HLA molecules in the different populations of peptides and *right,* median rank of the peptides or *E,G,* Analysis of peptides considered strong binders (threshold rank lower 0.5) *left,* number of peptides binding to the indicated HLA molecules in the different populations of peptides and *right,* median rank of the peptides. Statistical analysis was performed using one-sample Wilcoxon signed-rank test (****, p<0.0001).

**Fig S5.**
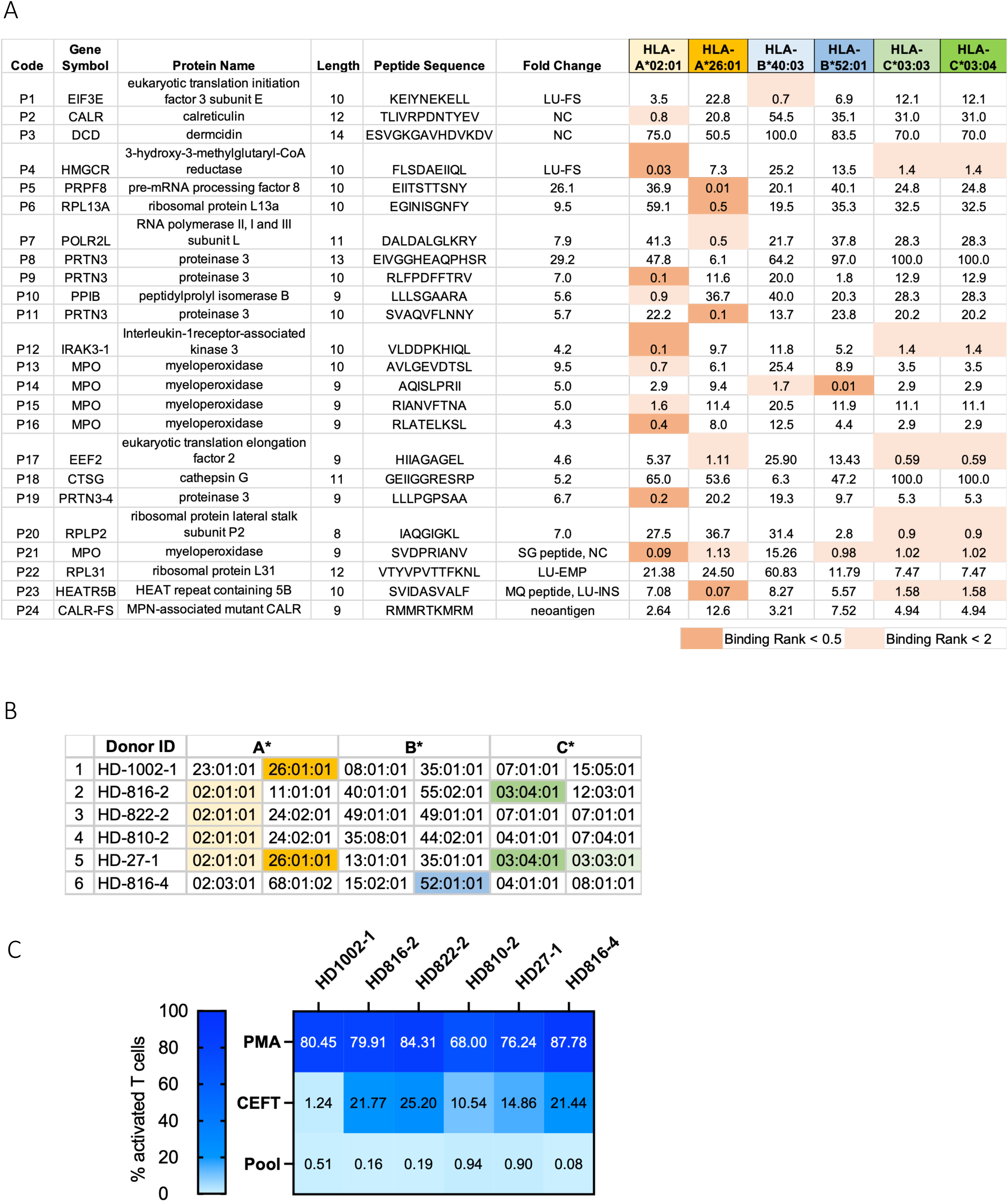
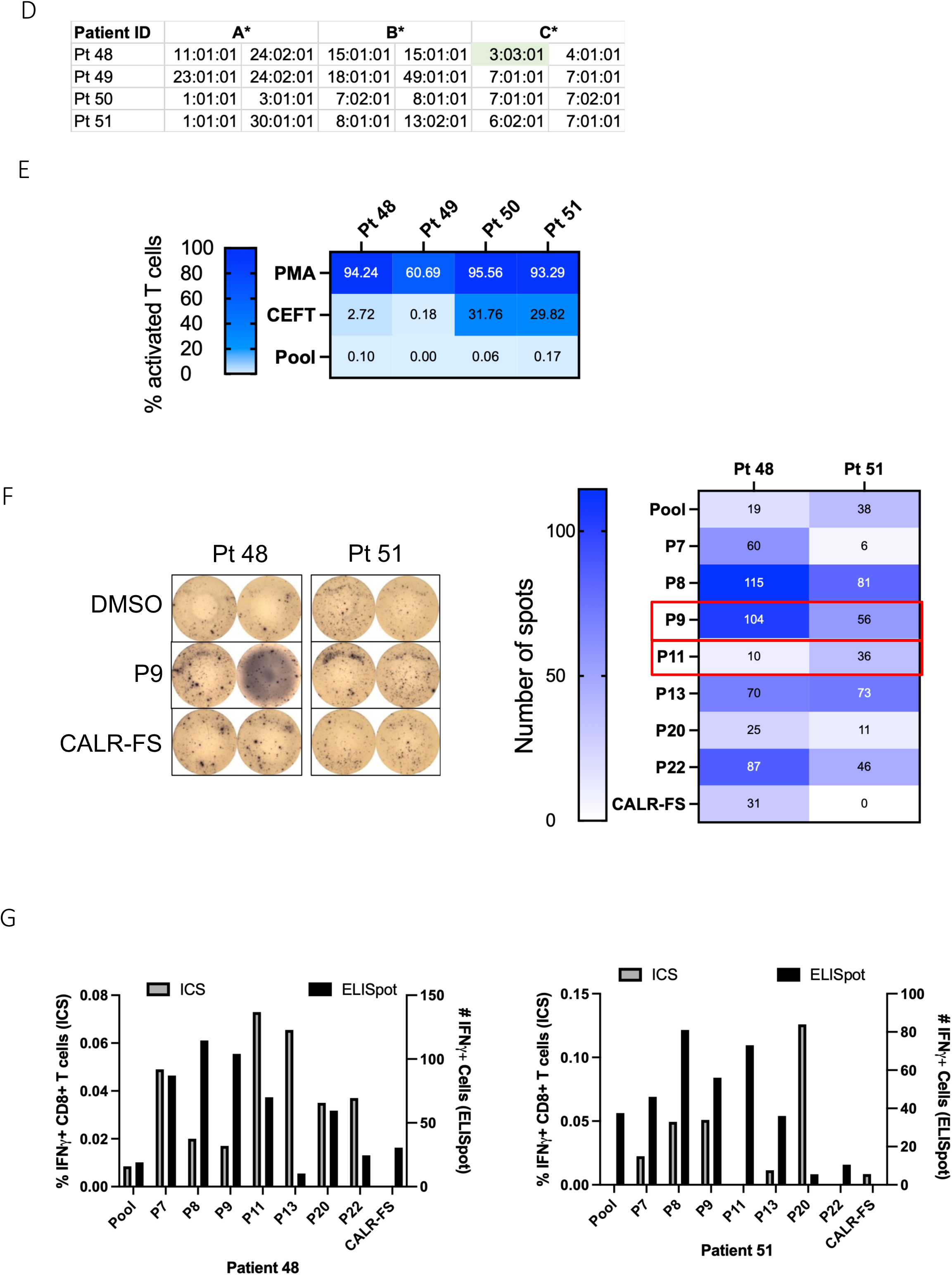
*A*, List of peptides selected for further immunogenicity analysis. FC: fold change, LU: likely unique peptides presented by MHC-I in both CALR-DEL and CALR-INS cells, LU-INS: likely unique peptides presented by MHC-I in CALR-INS cells, LU-Null: likely unique peptides presented by MHC-I in CALR-Null cells, MQ peptide: peptides identified by Maxquant but not SearchGui, NC: no change in level of peptide presentation by MHC-I. On the right the allotypes expressed in Marimo cells are shown with the predicted affinity of the peptides. *B,D* HLA typing of healthy donors (*B*) and patient donors (*D*). Allotypes in common with Marimo cells are highlighted. *C,E* The percentage of T cells activated by the controls used in the in vitro T cell activation assay in *C,* healthy donors and *E,* patient samples. *F,* representative images of the ELISPOT assay of two patients (*left*), and the normalized values of the spots observed (*right*). (*G*) Plots of the INF-γ production by activated T cells as measured by ELISpot vs intracellular cytokine staining (ICS).

**Fig S6.**
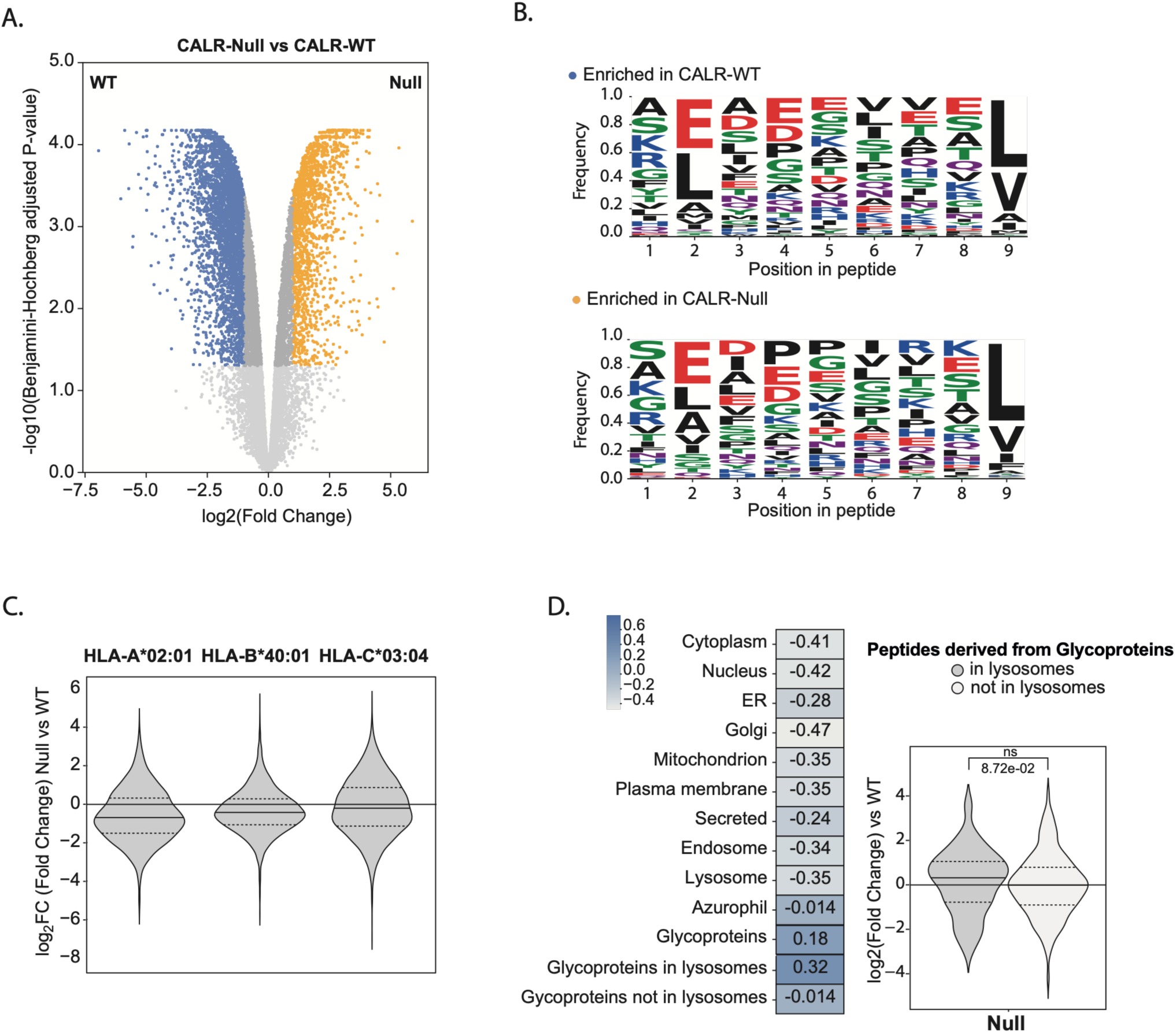
A. Volcano plot illustrating the differential expression analysis comparing the peptidome of CALR-Null Hap1 cells *versus* CALR-WT cells. B. Amino acid frequency at the positions P1 through P9 of the 9-mer peptides, which are enriched in WT (FC>2) vs those that are enriched in the CALR-Null cells (FC>2). C. Impact of CALR mutation or deficiency on the repertoire of peptides presented by the indicated HLA class I molecule. Log2 fold changes (Log2FC) in HLA class I–restricted peptide abundance was calculated by comparing the CALR-Null Hap1 cells to WT cells. Distributions are shown as violin plots, with the median indicated by a solid black line and the 25th and 75th percentiles by dotted lines. Statistical analysis was performed using one-sample Wilcoxon signed-rank test (****, p<0.0001).

